# Intersectional neuropeptide signaling in the bed nucleus of the stria terminalis coordinates dissociable nodes of social defense

**DOI:** 10.64898/2026.12.04.771146

**Authors:** Michael A. Conoscenti, Amy H. Monasterio, Wenxi Xia, Blake H. Turman, Nicholas B. Poll, Lorrin O. Malady, Camille P. Reynoso Fernandez, Lila E. Getson, Ismail A. Ahmed, Moriel Zelikowsky

## Abstract

Animals engage in species-specific defensive behaviors in response to perceived threat. While the circuits underlying individual defensive behaviors in response to predatory threat have been well characterized, the biobehavioral mechanisms that allow for the flexible coordination of defensive behaviors in response to social threat remain relatively unknown. Using in-depth behavioral quantification, unsupervised computational analyses, and in vivo imaging, we identified a state of social defense comprised of three distinct nodes that tile a social threat imminence continuum: asociality, social avoidance, and aggression. Cell-type-specific perturbations revealed that these nodes are controlled by distinct neuropeptide-expressing cells in the dorsal bed nucleus of the stria terminalis (dBNST) labeled by CRH, Tac2, or both. Spatiotemporally controlled co-transmission of both neuropeptides via simultaneous photo-uncaging within the dBNST was sufficient to drive social defense behavior across nodes. These findings reveal a role for the dBNST as a central orchestrator of social defense and identify the release of multiple, converging neuropeptides as a key mechanism regulating defensive behavior.

## INTRODUCTION

The execution of defensive behavior is a critical component of survival, and the selection of which defensive behavior to perform is motivated by the proximity of a threat^1–4^. The function of threat imminence in driving adaptive defensive behaviors has been well established in the context of predator-prey interactions^1–3,5–9^. However, animals also engage in defensive behavior in social settings, when conspecifics are perceived as threats^10–18^. Yet, the behavioral and biological mechanisms underlying a broader social defensive state remain largely unexplored.

While recent work has identified key regions^18–28^ and subnuclei^29,30^ that mediate distinct social behaviors, whether there is a central coordinator that orchestrates social defensive behavior along an imminence continuum remains unknown. The bed nucleus of the stria terminalis (BNST) is a limbic structure widely implicated in the regulation of stress, sustained fear, and anxiety^18,31–41^. While the BNST is known for mediating the effects of stress and anxiety, recent research implicates this region in a wide array of social behaviors as well^40,42–46^. Furthermore, the BNST is thought to act as a central coordinator of behavior across a variety of contexts^1,42,47,48^, making it a prime candidate for the central coordination of behavior states.

The BNST is a highly heterogeneous structure, comprised of 18 subregions, commonly divided into anterior/posterior and dorsal/ventral subdivisions^42,47,49–51^. The anterodorsal aspect (dBNST) is particularly well-suited for orchestrating defensive social behavior, largely due to its known role in anxiety, fear, and social avoidance^26,39,42,50,52,53^. In addition, the dBNST contains a wide variety of genetically defined cell populations expressing distinct signaling molecules implicated in socio-emotional behaviors^18,25,43,48,54,55^. However, the direct impact of these molecules on social behavior – as opposed to the impact of the cells that express them – remains underexplored.

Previous work from our group and others has identified the neuropeptides tachykinin 2 (Tac2) and corticotropin-releasing hormone (CRH) as mediators of defensive behavior^18,56–60^. Indeed, Tac2 has been implicated in fear learning and aggression^18,56–58^, while CRH has been implicated in the stress response^61^ and social approach^62,63^. In the dBNST, CRH signaling increases anxiety-like behavior and decreases prosocial behavior during social interaction^52^. Intriguingly, CRH is co-expressed in ∼50% of dBNST Tac2 cells^18^. However, how these two neuropeptide-expressing populations, and their intersection, mediate defensive social behaviors has yet to be investigated.

Here, we targeted the Tac2 and CRH systems in the dBNST to investigate their roles in coordinating social defense. Using the resident intruder assay, we generated a state of social defense by either introducing a threatening conspecific or exposing animals to prior stress. Behavioral and computational analyses revealed that this state comprises three primary behavioral nodes: asociality, social avoidance, and aggression. Subsequent gain-of-function perturbations and *in vivo* imaging revealed that the dBNST is a sufficient mediator of social defense and that distinct cell populations within the dBNST are sensitive to distinct nodes of defensive behavior. Genetically targeted photo-stimulation of CRH+, Tac2+, or CRH∩Tac2+ dBNST cells was sufficient to drive decreased prosocial behavior, increased aggression, and increased social avoidance, respectively. Finally, because cell-type-specific photostimulation releases the full complement of transmitters contained within a given population, it cannot isolate the contribution of an individual neuropeptide from that of the cell that produces it. To directly interrogate neuropeptide action, we developed novel optopharmacological analogs of CRH and Tac2 that are biologically inert until photolysis, enabling release with spatial restriction to the illuminated volume and temporal precision aligned to ongoing behavior. Intra-dBNST delivery and simultaneous uncaging of both neuropeptides was sufficient to drive decreases in prosocial behavior and increases in social avoidance, but not aggression, suggesting a role for the convergent action of these signaling molecules in social defense.

## RESULTS

### Social defensive behavior is characterized by distinct nodes

A threat imminence continuum defines defensive behavior in a predatory context^3^. To test whether defensive behavior in a social context operates similarly to predatory defense, we used the resident intruder (RI) assay to examine a range of social defensive behaviors (Figure 1A)^64^. To generate a social defense state, we either externally or internally increased the degree of conspecific threat. To increase externally-generated threat, we paired mice with an aggressive CD-1 intruder mouse (THRT). To increase internally-generated threat, mice received a single session of footshock 48 hours prior to the RI assay and were paired with a docile BALB/c intruder (STRS)^21^. Control mice remained unstressed and were paired with BALB/c intruders (Figure 1A). Mice in high threat and stress conditions exhibited changes in three primary categories of behavior compared to control (CTRL) mice: decreased prosocial behavior (“asociality”; ie., investigation, grooming; Figures 1B-D and S1A), increased social avoidance (ie., freezing, thigmotaxis; Figures 1E and S1B), and increased aggression (ie., attack, barbing; Figures 1F and S1C). These effects could not be attributed to changes in individual behaviors (Figures S1A-D).

**Figure 1.**
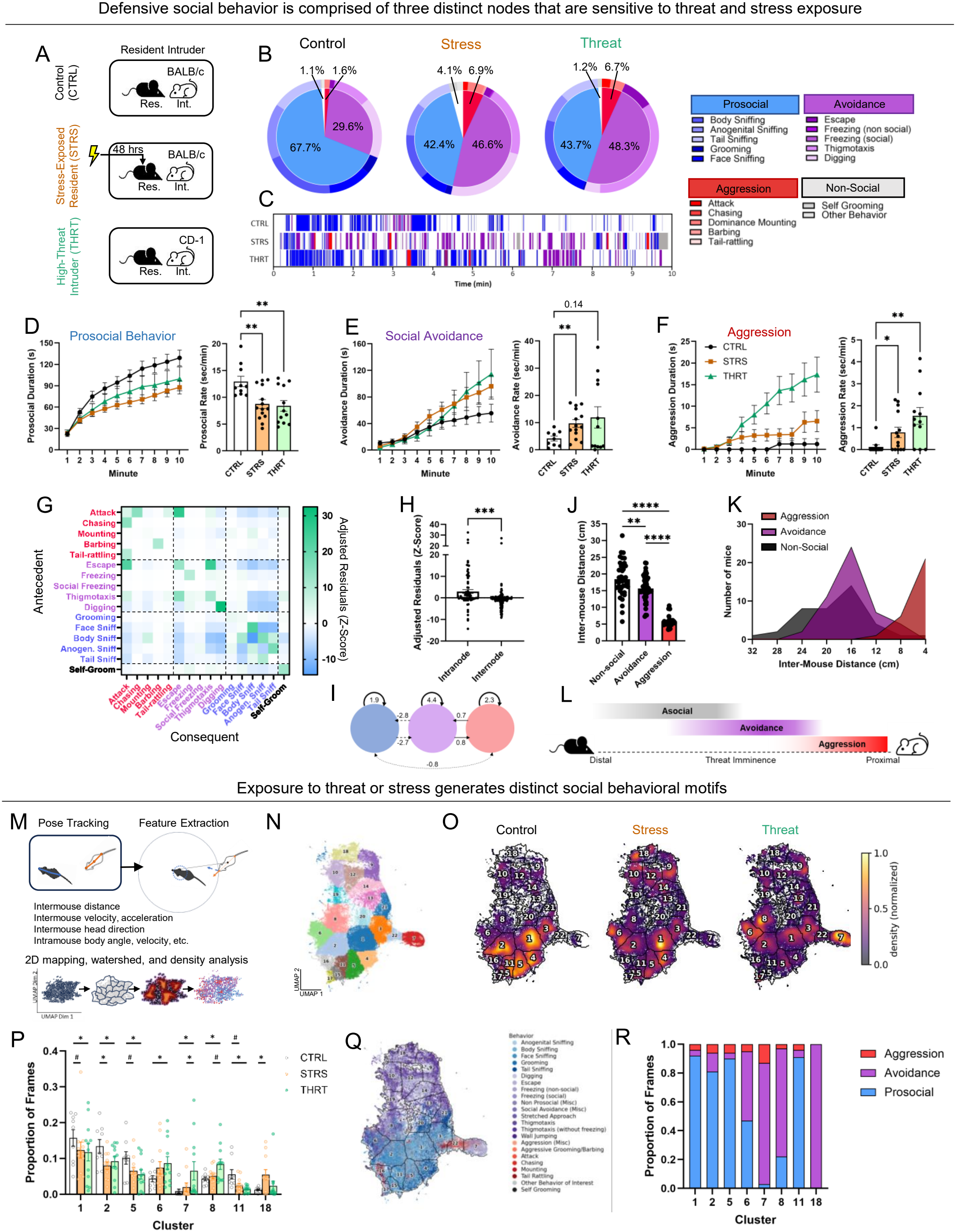
| Defensive social behavior, characterized by distinct nodes, can be triggered by exposure to a threatening conspecific or by a stress-induced shift in internal state. (A) Experimental design. (B) Behavior proportions and (C) sample raster plots. (D) STRS and THRT mice exhibit decreased prosocial behavior compared to CTRL mice, as evidenced by cumulative duration over time (Mixed-design ANOVA), as well as prosocial rate across the session (One-way ANOVA, Tukey post hoc test). (E) STRS and THRT mice exhibit increased social avoidance compared to CTRL mice, as evidenced by cumulative duration over time (Mixed-design ANOVA), as well as social avoidance rate across the session (Welch’s ANOVA, Dunnett post hoc test). (F) STRS and THRT mice exhibit increased aggression compared to CTRL mice, as evidenced by cumulative duration over time (Mixed-design ANOVA), as well as aggression rate across the session (Welch’s ANOVA, Dunnett post hoc test). (G) Adjusted residual z-scores for lag sequential analysis of behavior sequences. (H) Behaviors are most often preceded by other behaviors within the same behavioral node (Welch’s t-test). (I) Schematic summarizing sequence probabilities. (J) Aggression, social avoidance, and non-social behaviors occur at distinct intermouse distances (One-way ANOVA, Tukey post hoc test). (K) Histogram of the intermouse distance during social behaviors. (L) Model of social threat imminence. (M) UMAP analysis pipeline. (N) UMAP and segmentation for all mice. (O) Density heatmaps showing behavior occupancy for each group in UMAP space. (P) Group cluster occupancy for clusters with a significant group difference (mixed-design ANOVA, Tukey post hoc test). (Q) Behavior labels for frames across UMAP space. (R) Cluster occupancy for behavior nodes; the proportion of an individual cluster’s behavior spent in each node. Mean ± SEM. *p<0.05, **p<0.01, ***p<0.001., ****p<0.0001.

To determine whether this state of social defense comprises distinct nodes, as observed in predatory threat^3^, we analyzed the spatiotemporal dynamics of social defensive behavior. Using lag-sequential analysis^65,66^ of behavioral annotations (state lag +1), we found that behaviors of the same category (prosocial, avoidance, aggression, non-social) were more likely to precede one another (intranode transitions) relative to behaviors across categories (internode transitions), suggesting that these behaviors exhibit temporal clustering (Figures 1G-I and S1F). Additionally, quantification of the distance between animals during each behavior showed that non-social, avoidance, and aggressive behaviors occurred at distinct inter-mouse distances, such that aggressive behaviors occurred when mice were in close proximity to each other, non-social behaviors when mice were distant, and avoidance behaviors at a middle distance (Figures 1J-K). These findings demonstrate that social defense comprises behaviors clustered into three primary nodes that emerge depending on the imminence of threat (Figure 1L).

### Exposure to high external threat or internal stress generates distinct social defense motifs

To further characterize the social defense state induced by internally or externally generated conspecific threat, we turned to unsupervised analyses of features extracted from tracked body points of mice during the RI assay ^28,67–69^. Thirty-three features were extracted from the tracked data, defined by inter- and intra-mouse velocity, acceleration, and body position, in order to capture the movements, positions, and postures of mice during social interaction (Figure 1M; see Method). For each frame, features were embedded into a Uniform Manifold Approximation and Projection (UMAP) 2D manifold, which was followed by density-based clustering using a watershed algorithm (Figures 1N and S1G). We found differential cluster occupancy among the control, stress, and conspecific threat conditions, suggesting that distinct experiences can be captured by features extracted from postural data alone (Figures 1O and 1P). We overlaid manual behavior annotations onto individual frames that comprised our UMAP and found that the clusters in which we observed greater frame occupancy by stress and conspecific threat conditions compared to controls largely corresponded to aggression or social avoidance frames (Clusters 6, 7, 8, 18). Conversely, the stress and conspecific threat conditions showed lower occupancy in clusters represented by prosocial frames (Clusters 1, 2, 5, 11; Figures 1Q-R and S1G-I). Overall, these findings are consistent with the behavior group effects observed (Figures 1A-L), and demonstrate that increasing external threat or internal stress is sufficient to induce a state of social defense.

### Separable populations of dBNST cells encode distinct social defense nodes

The BNST mediates a wide suite of defensive and social behaviors across a variety of contexts^38,42,43,47,50,52,70–72^. To determine if the dBNST encodes a state of social defense, we used *in vivo* calcium imaging to investigate whether distinct populations of dBNST cells are tuned to distinct nodes of social defense. Mice were injected with a GCaMP-expressing virus (AAV-hSyn-GCaMP6f) and implanted with an integrated GRIN lens (0.6mm × 7.3mm) over the dBNST. To assess neural ensemble activity during social defensive behavior, mice were exposed to footshock, and dBNST cells were subsequently imaged using a miniature microendoscope during the RI assay (Figures 2A-C and S2A). Behavior-tuned cells were identified using a cell’s mean z-scored activity during each behavior node (Prosocial, Aggression, Social Avoidance, or Non-social) compared to a null distribution generated by circularly shuffling its trace (p<0.05). Socially sensitive cells represented 49 ±4% of the total population captured in recordings. We found that there were cells in the dBNST whose activity was tuned to either prosocial behavior, social avoidance, aggression, or non-social behavior (Figures 2D-G and 2J). These behavior-modulated populations were represented by largely non-overlapping cell populations, with the largest population tuned to prosocial behavior, followed by aggression and avoidance (Figures 2H-I). A small population of cells showed mixed tuning to aggression and prosocial behavior (Figures 2H-I and S2D). Mice that were non-aggressive had a higher proportion of cells tuned to social avoidance and non-social behaviors (Figure S2B). This predominant tuning to prosocial behavior (Figures 2D/I and S2C/E) is consistent with prior work from our lab^28^, including an increase in BNST population activity during the first social interaction with an intruder (Figures S2C and S2E). Together, these results indicate that the dBNST contains distinct populations sensitive to different nodes of defensive social behavior, suggesting that the dBNST may serve to orchestrate behavior across a broader social defensive state.

**Figure 2.**
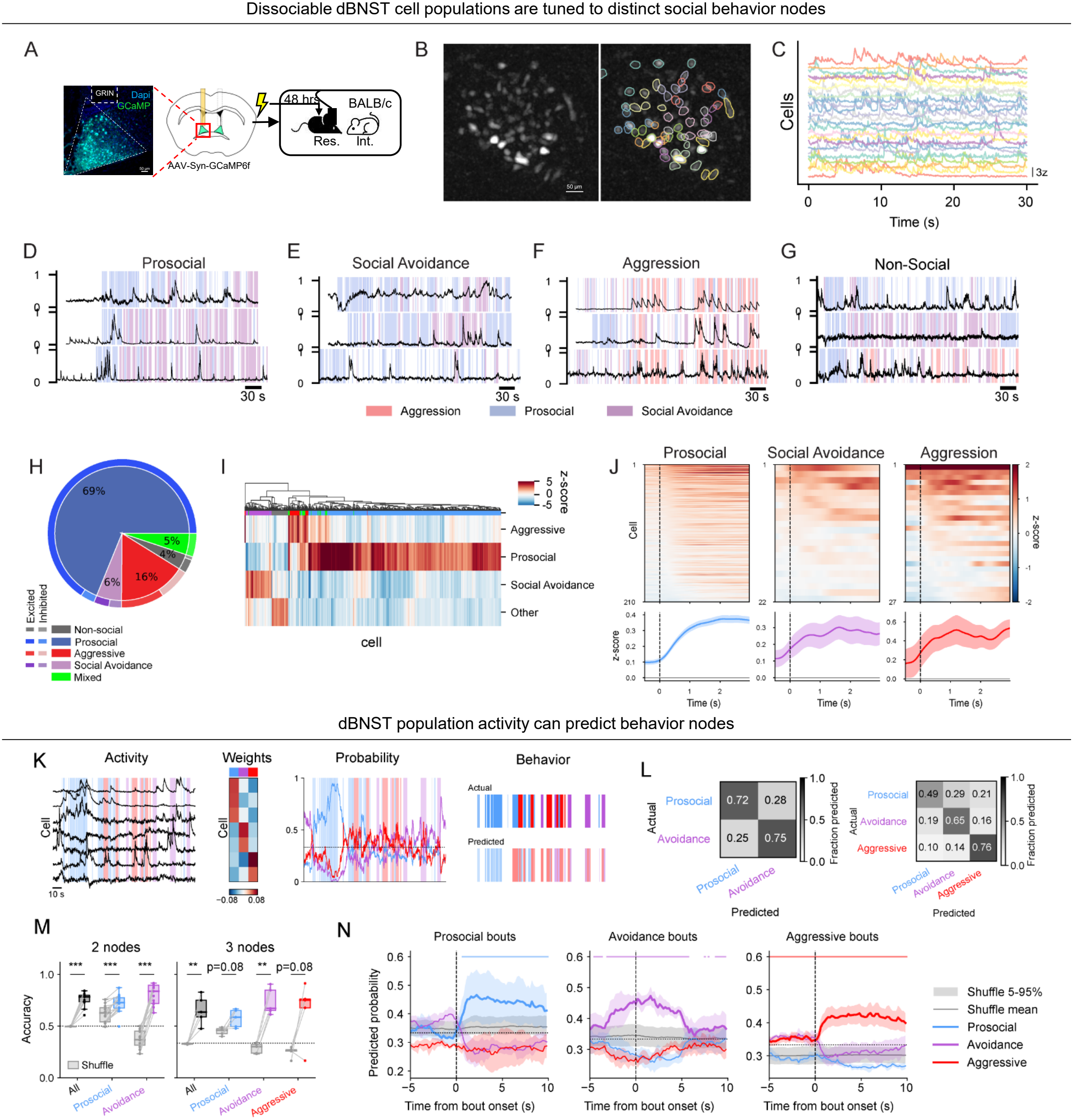
| Neural correlates of social defense and investigation are present in the dBNST. (A) Experimental design showing viral targeting and lens placement over dBNST. (B) Representative image of focal plane and CNMFe-identified cell map. (C) Example cell traces. Scale bar indicates 3z in normalized dF/F units. (D-G) Example cell traces for cells tuned to prosocial, social avoidance, aggression, or non-social behavior. Traces are normalized to each cell’s maximum. (H) Pie chart depicting the proportion of the cell population tuned to each node of social behavior. Mixed indicates pro-social and aggressive co-tuned cells. (I) Heatmap of z-scored activity of positively tuned cells (z>0, p<0.05) in the BNST across mice. Cells are hierarchically clustered and their tuned behavior classification is indicated in the color bar above. (J) Bout triggered average (bottom, averaged over cells) and heatmap (individual cells across mice) for cells tuned to behavior nodes. Activity is z-scored and aligned to prosocial behavior (left, blue), social avoidance (purple, middle), and aggression bout start (red, right). (K) Decoding model. Population activity was used to fit logistic regression in which cell weights informed the probability of given behavioral nodes. Time bin predictions were generated based on the node with highest probability. (L) Example confusion matrices for one mouse in a session with no aggression (left) and aggression (right) (M) Decoder accuracy for sessions with 2 (left, n=15 sessions from 9 mice) or 3 (right, n=5 sessions from 4 mice) behavior nodes present. The dashed line represents chance level for 2 and 3 behavior categories and gray box plots are balanced accuracy from null model where behavior labels were shuffled. Black is balanced accuracy averaged across all behavior categories. Paired t-tests with Holm-Bonferroni correction (for individual node tests) compared to null model with shuffled bout labels. (N) Predicted probability averaged across bouts aligned to bout starts for prosocial (left: 42 bouts, 4 mice), social avoidance (middle: 30 bouts, 4 mice) or aggression (right: 107 bouts, 4 mice) bouts. Error bars for colored lines indicate SEM. Gray indicates mean and 5^th^-95^th^ percentile for shuffled bout-aligned averages. Colored bar above trace indicates time bins where predicted behavior exceeds the 95^th^ percentile of the shuffled distribution. ** p <0.01 *** p <0.001.

### dBNST population activity predicts social defense nodes

Given the presence of cells tuned to different social defense nodes, we hypothesized that dBNST population activity would be informative of the animal’s current defensive state. To test this, we fit a decoder to each animal’s population activity to predict which behavior node the animal was most likely in at each time step (Figure 2K, S2F, Methods). On held-out behavior bouts, the decoder was able to predict the animal’s current state above chance and significantly greater than a null model where behavior bout labels were randomly shuffled (Figure 2L-M, S2F). At the onset of behavior bouts, the predicted probability of the correct node increased above shuffled values (Figure 2N, S2G). These findings demonstrate that an animal’s current state along the continuum of social defense can be decoded from population activity in the dBNST.

### Optogenetic activation of the dBNST induces a state of social defense

Because we found that neural activity in the dBNST correlates with social defensive behavior (Figure 2), we next asked whether optogenetic activation of the dBNST is sufficient to induce a state of social defense. Wildtype mice expressing ChR2 (AAV5-hSyn-ChR2-EYFP) in the dBNST received intermittent light stimulation across the RI assay (Figure 3A). Mice exhibited increased aggression and decreased prosocial behavior during light “On” periods (Figures 3B and S3A), demonstrating that the dBNST is sufficient to generate multiple nodes of social defensive behavior. Consistent with these findings, DREADD-mediated silencing of dBNST neurons decreased aggression in stressed mice specifically (Figure S3B).

**Figure 3.**
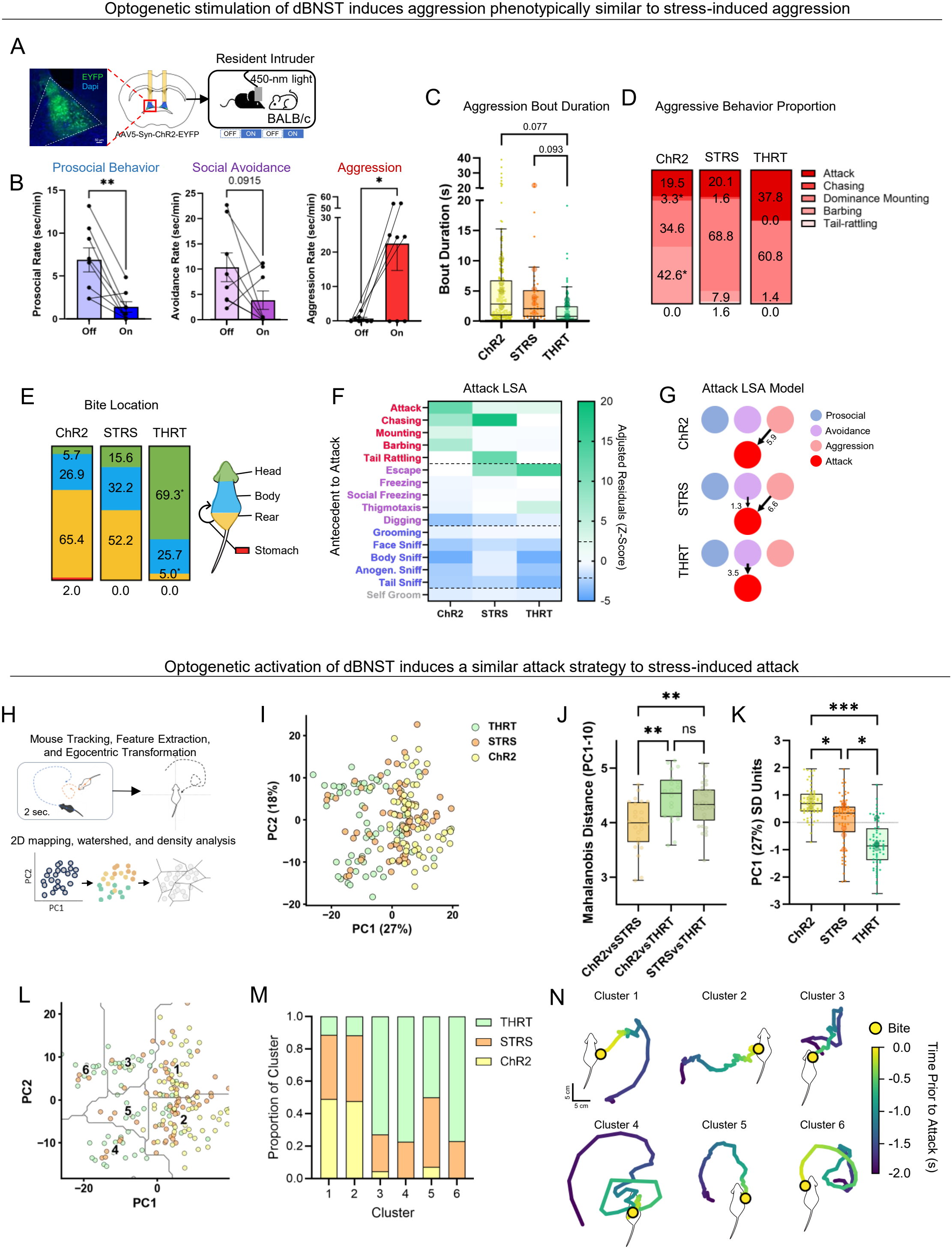
| Optogenetic stimulation of the dBNST induces a defensive social state phenotypically similar to STRS. (A) Experimental design. (B) Mice exhibit increased aggression and decreased prosocial behavior when the dBNST is optically stimulated (paired t-test). (C) Bout durations of aggression induced by optogenetic stimulation and STRS are longer than aggression bouts in THRT mice (Nested ANOVA, Tukey post hoc test). (D) ChR2 mice exhibit a higher proportion of aggressive behavior credited to chasing and barbing when compared to STRS and THRT groups (Kruskal-Wallis test, Dunn’s post hoc test). (E) ChR2 and STRS mice predominantly bite the rear of the intruder during attack, while THRT mice primarily attack the head (One-way ANOVA, Tukey post hoc test). (F) Attack is primarily preceded by other aggressive behaviors in ChR2 and STRS mice, and by avoidance behaviors in THRT mice. (G) Model of attack sequence. (H) PCA analysis pipeline for attack approaches. Features including 2d path in the 2s before attack start time, velocity of each mouse, and facing angle between mice were used for PCA. (I) Distribution of attack approach bouts (individual points) across PC1 and PC2 space, color-coded by group (n=193 bouts from N=15 animals: THRT 64 bouts from 5 animals; STRS 68 bouts from 6 animals; ChR2, 61 bouts from 4 animals). Percentages on axis labels show % of explained variance for the top two PCs. (J) ChR2 and STRS attack approach bouts are closer in PC space than THRT bouts. Average Mahalanobis distance of all bouts across all possible pairs of animals (One-way ANOVA, Tukey post hoc test). (K) ChR2, STRS, and THRT bouts are significantly different along PC1. Small dots represent individual bouts; large dots represent means of individual mice (Linear mixed-effects model, Bonferroni-corrected post hoc comparisons). (L) Clustering of attack bouts, distributed across PC1 and PC2 space. (M) Clusters 1 and 2 show greater ChR2 and STRS occupancy, while clusters 3-6 show greater THRT occupancy. (N) Sample attack bouts for each cluster. Color scale indicates the trajectory along the attack approach (yellow = attack start). Mean ± SEM. *p<0.05, **p<0.01, ***p<0.001.

While we were able to target the dBNST to optogenetically induce aggression, the nature of this stimulated aggression remained unknown. To determine whether the defensive phenotype of optogenetically stimulated dBNST mice was most similar to the social defensive phenotype of mice that were stress-exposed prior to social interaction, compared to mice that were exposed to increased conspecific threat, we examined the length of individual bouts of aggression under all three conditions and found that the average bout duration of optogenetic-induced aggression was similar to that of stressed mice, and greater than that of mice exposed to a threatening conspecific (Figure 3C). We next examined the type of aggressive behaviors exhibited in each group and found that light-stimulated mice showed a similar proportion of attack to the stress condition, but a decreased proportion of aggression attributed to dominance mounting and an increase in barbing compared with the stress and threat conditions (Figures 3D and S3C). When we examined behavioral features specific to attack, we found that ChR2 mice bit the rear of the intruder more often, and the head and neck area less often, consistent with bite locations produced by mice in the stress condition and in contrast to mice in the conspecific threat condition (Figures 3E and S3D). Additionally, lag sequential analysis (State lag +1) revealed that aggressive behaviors tended to precede other acts of aggression in light-stimulated mice, similar to that observed in stressed mice. This was in contrast to mice exposed to conspecific threat, where attacks were largely preceded by avoidance behaviors such as escape and thigmotaxis (Figures 3F-G). These findings indicate that dBNST stimulation induces a unique aggressive state that shares characteristics with stress-induced aggression.

### Optogenetic activation of the dBNST induces an attack strategy similar to stress-induced attack

We found that dBNST stimulation induces aggression that shares several behavioral characteristics with stressed mice (Figures 3C-G). We next used unsupervised analyses of features extracted from tracked body points to ask whether the attack strategy of ChR2 mice was similar to that of stressed mice. Animal body points were tracked, and features of resident and intruder mice, including velocity, facing angle, and approach path, were extracted from “attack approach” epochs (the two seconds preceding attack initiation) for all groups. To compare similarity in attack initiation behaviors, we performed PCA on the extracted features, followed by density-based clustering of the individual bouts (Figures 3H-I and S3E-F). Using Mahalanobis distance as a normalized measure of low-dimensional separation between bouts, we observed that attack approach bouts from the ChR2 and stressed groups were closer together in PC space than those from the conspecific threat group (Figure 3J). Interestingly, all three groups demonstrated distinct loadings onto the first principal component (PC1), with the ChR2 and threat group bouts being the most separable (Figures 3I and K). This group effect was not replicated in PC2 space (Figure S3J). Variation along the PC1 axis generally reflected direction of attack and relative velocities of each mouse (Figures S3G-I). We used a watershed to identify clustering of attack bouts in PC1 and PC2 space and identified two clusters with greater ChR2 and stress group occupancy, characterized by attacks from behind and the side, and four with greater threat group occupancy, characterized by frontal or bilateral attack approaches (Figure 3L-N). Importantly, individual mice did not dominate one cluster (Figures S3E-F). These findings indicate that dBNST stimulation induces an attack phenotype most similar to stress-induced attack, characterized by rear and flank approaches immediately prior to attack.

### Distinct neuropeptide-expressing cell populations in the dBNST drive dissociable social defense nodes

We found that photostimulation of the dBNST was sufficient to generate social defense behaviors (Figure 3) and that the dBNST encodes behaviors across the social defense state via largely non-overlapping cell populations (Figure 2). We next tested whether the dBNST coordinates behaviors across social defense nodes via distinct neuropeptide-expressing cell populations.

The dBNST expresses a highly heterogeneous set of neuropeptides^42,43,73^. Therefore, we first sought to identify socially sensitive cell types within the dBNST (Figure 4A). Using *in situ* hybridization in brains extracted from mice following the RI assay, we quantified cFos co-expression in cell populations expressing the following neuropeptides: Tac2, CRH, arginine vasopressin (AVP), and oxytocin receptor (OXTR), as these have all been implicated in BNST’s mediation of socio-emotional behaviors^18,25,43,48,54,55^. We found that CRH- and Tac2-expressing cells accounted for approximately 10% of the total cell population but 68% of the cFos-expressing population (Figures 4B-E and S4A). Cells co-expressing Tac2 and CRH co-expressed cFos at a significantly higher proportion than OXTR-expressing and AVP-expressing populations, which showed minimal to no cFos co-expression (Figures S4B-D).

**Figure 4.**
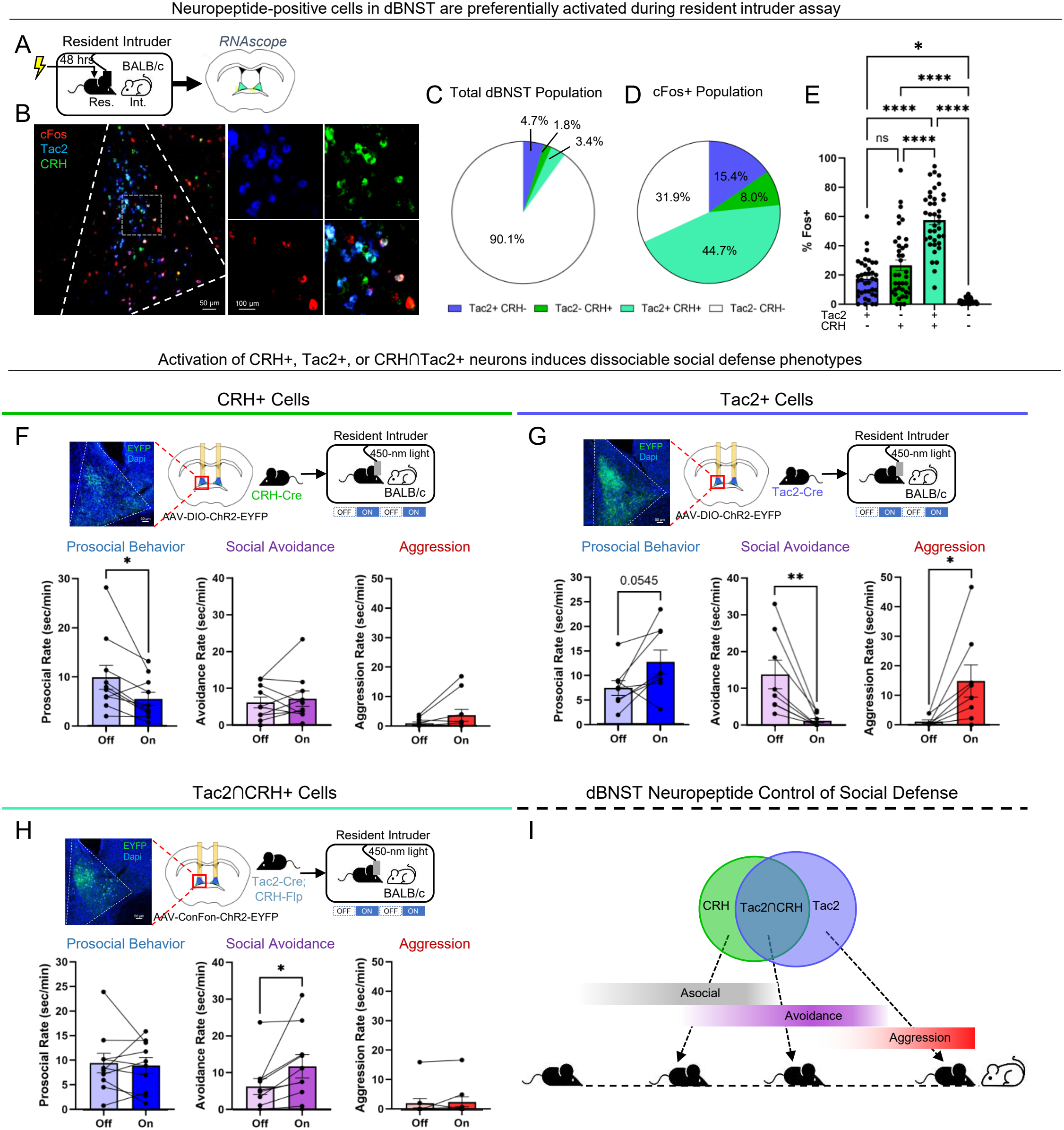
| Distinct neuropeptide-positive neuron populations in the dBNST are responsible for dissociable social defense phenotypes. (A) *In* situ hybridization experimental design. (B) Imaging exemplar and expression ratio. (C) Percent of dBNST population with CRH and/or Tac2 labeling. (D) Percent of cFos+ population with CRH and/or Tac2 co-labeling. (E) Proportion of CRH- and Tac2-expressing cells co-labeled with cFos (Nested ANOVA, Tukey post hoc test). (F) Optogenetic stimulation of CRH-expressing neurons decreases prosocial behavior, but has no effect on social avoidance or aggression (paired t-tests). (G) Optogenetic stimulation of Tac2-expressing neurons increases aggression (paired t-tests). (H) Optogenetic stimulation of Tac2∩CRH-expressing neurons increases social avoidance, but has no effect on prosocial behavior or aggression (paired t-tests). (I) Working model. Mean ± SEM. *p<0.05, **p<0.01, ***p<0.001. ****p<0.0001.

To identify the role of these socially sensitive CRH- and Tac2-expressing cells in the control of social defense behavior, we used a genetically targeted viral approach to optogenetically stimulate CRH+, Tac2+, or CRH∩Tac2+ dBNST cells. We injected Cre-dependent or Cre- and Flp-dependent viruses expressing ChR2 into the dBNST of CRH-Cre, Tac2-Cre, and Tac2-Cre;CRH-Flp mice and optically stimulated mice during the RI assay. We found that activation of CRH-expressing neurons in the dBNST decreased prosocial behavior, but had no effect on social avoidance or aggression (Figure 4F). Conversely, when Tac2-expressing neurons were activated, mice exhibited increased aggression, but did not show reliable changes in prosocial behavior (Figure 4G). Finally, when dBNST Tac2- and CRH-co-expressing neurons were activated, mice exhibited increased social avoidance, but no change in aggression or prosocial behavior (Figure 4H). These effects could not be attributed to light stimulation alone (Figure S4E). These findings demonstrate that CRH-expressing, Tac2-expressing, and Tac2∩CRH co-expressing dBNST neurons are sufficient to drive decreased prosocial behavior, increased aggression, and increased social avoidance, respectively, and that these behaviors tile a social threat imminence continuum (Figure 4I).

### Neuropeptide signaling in the dBNST is sufficient to drive low-imminence social defense

Building on our discovery that stimulation of dBNST cells expressing CRH and/or Tac2 sufficiently drives dissociable nodes of social defense (Figure 4), we tested whether the release of the associated neuropeptides in the dBNST is sufficient to drive defensive social behavior. To address this question, we developed optopharmacological analogs^74–77^ of CRH and neurokinin B (NkB; the peptide encoded by the Tac2 gene) by incorporating a 4,5-dimethoxy-2-nitrophenyl photolabile moiety at their C-termini (Figures 5A and S5A-E). To characterize the optical properties of the caged-NkB and caged-CRH, UV–Vis absorption spectra of the native and photocaged peptides was performed^78^. Both photocaged neuropeptides exhibited appreciable absorption at 355 nm, whereas their native counterparts showed negligible absorption at this wavelength (Figures 5B-C). These spectral properties support the selection of 365 nm light for subsequent photoactivation studies. Upon irradiation at 365 nm, both photocaged neuropeptides were progressively converted to their canonical counterparts. Canonical NkB was detectable within 0.5 min and increased through 5 min as the caged-NkB peak declined (Figure S5F). For caged-CRH, illumination generated a second ion series matching that of canonical CRH (Figure S5G), which was detectable within 0.5 min and increased progressively through 10 min. Together, these data establish that both caged neuropeptides release their canonical peptides upon UV illumination.

**Figure 5.**
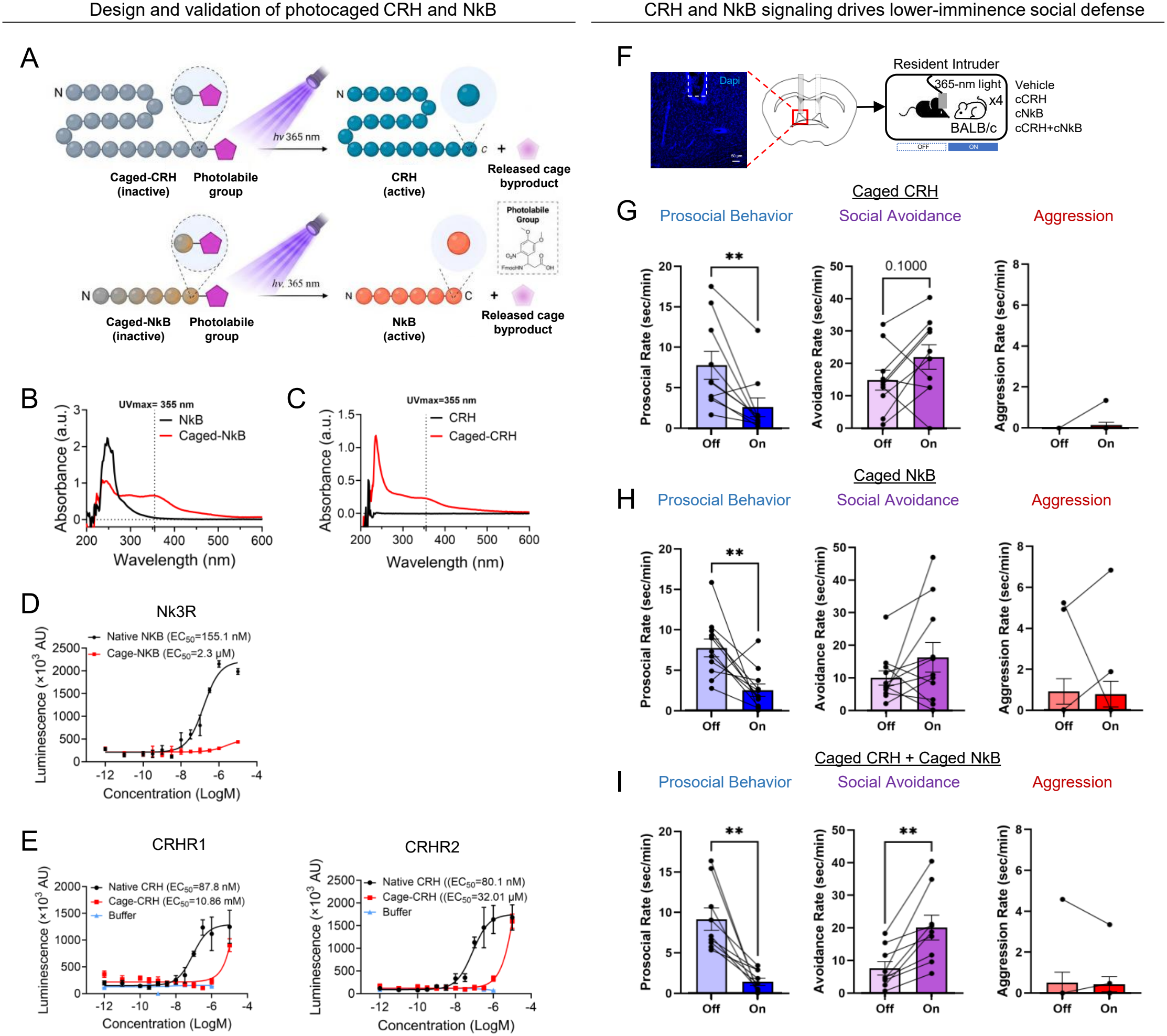
| Neuropeptide signaling in the dBNST is sufficient to drive lower-order social defense, but not aggression. (A) Design and photoactivation of C-terminally caged CRH and NkB. (B) UV/Vis absorbance spectra of NkB and cage-NkB. The dotted line indicates the stimulation wavelength (365nm). (C) UV/Vis absorbance spectra of CRH and cage-CRH. The dotted line indicates the stimulation wavelength (365nm). (D) Concentration-response curve of Nk3R stimulated by NkB and cage-NkB in the Tango assay. (E) Concentration-response curve of CRHR1 (left) CRHR2 (right) stimulated by CRH and cage-CRH in the Tango assay. (F) Experimental design. (G) Uncaging CRH decreases prosocial behaviors, causes a trend toward decreased avoidance, and has no effect on aggression (paired t-tests). (H) Uncaging NkB decreases prosocial behavior, but has no effect on avoidance or aggression (paired t-tests). (I) Simultaneous uncaging of CRH and NkB decreases prosocial behavior and increases social avoidance, but has no effect on aggression (paired t-tests). Mean ± SEM. *p<0.05, **p<0.01.

To assess whether photocaging renders CRH and NkB functionally inert in the absence of light and enables the restoration of their biological activity upon illumination, we performed PRESTO-Tango assays^79,80^, which measure β-arrestin recruitment in response to ligand-induced receptor activation. Native NkB activated Nk3R with an EC₅₀ of 155.1 nM, while caged-NkB elicited minimal responses, even at the highest concentration tested (Figure 5D). Similarly, Native CRH activated CRHR1 and CRHR2 with comparable potencies (EC₅₀ = 87.8 and 80.1 nM, respectively), whereas caged-CRH exhibited negligible activity at nanomolar concentrations and detectable responses only at micromolar concentrations (Figure 5E). Together, these results demonstrate that C-terminal photocaging substantially suppresses receptor activation, minimizing residual activity prior to photorelease.

To test whether NkB, CRH, or both were sufficient to drive defensive behavior, mice were implanted with a multifluid injector directly above the dBNST to enable local infusion and light stimulation at the same site. Prior to the RI assay, caged-CRH, caged-NkB, both, or vehicle were infused into the dBNST (Figure 5F). We found that uncaging CRH decreased prosocial behavior (Figure 5G). Similarly, uncaging NkB decreased prosocial behavior (Figure 5H). However, simultaneous uncaging of both CRH and NkB decreased prosocial behavior and increased social avoidance (Figure 5I), suggesting that the two neuropeptides work collectively to drive multiple defensive behaviors. There were no changes to aggression under any condition (Figures 5G-I). Light stimulation alone did not sufficiently drive changes in social behavior under the vehicle-control condition (Figure S5H). These behavioral effects were largely recapitulated by infusing corticotropin-releasing hormone receptor 1/2 (Urocortin 1) and neurokinin 3 receptor (NkB) agonists into the dBNST prior to the resident intruder assay (Figures S5I-L). These findings indicate that convergent intra-dBNST CRH and NkB signaling is sufficient to drive low-imminence social defense behaviors but not aggression.

## DISCUSSION

Collectively, our results identify the dBNST as a key mediator of social defense and demonstrate that distinct neuropeptide-expressing cells within the dBNST coordinate dissociable nodes of defensive behavior. We found that increasing either internally or externally generated threat is sufficient to drive a state of social defense and identified this state to be characterized by three behavioral nodes: asociality (decreased prosocial behavior), social avoidance, and aggression. We found that dissociable populations of cells in the dBNST encode prosocial, avoidance, and aggressive behaviors, that these behavior states are decodable from dBNST population activity, and that optogenetic activation of the dBNST is sufficient to induce a defensive state. Subsequent cell-type-specific gain-of-function experiments revealed that activation of cells expressing Tac2, CRH, or both is sufficient to drive dissociable defensive nodes along a threat imminence continuum. Importantly, we found that intra-BNST infusion of CRH and NkB was sufficient to drive decreases in prosocial behavior and increases in social avoidance. Collectively, these results are the first to demonstrate that social defense behaviors are organized along a social threat imminence continuum and that the nodes comprising this continuum are controlled by distinct, yet converging, neuropeptides in the dBNST.

The predatory imminence continuum is defined by hierarchical nodes of behavior that are differentially invigorated by the proximity of threat^1–3,81,82^. Predatory imminence behaviors are sensitive to threat proximity, temporal spacing, and the quality of aversive stimuli in both animal models and human studies^2,5–9,83,84^. This framework has traditionally been sequestered to models of predatory threat. However, here we found that social defensive behaviors share many qualities with defensive behaviors elicited by predatory threat. Indeed, the arsenal of social defense behaviors appears to cluster in time, space, and perceived motivation into three main nodes: asociality, social avoidance, and aggression. Intriguingly, these three nodes parallel the nodes of the predatory imminence continuum, in which a pre-encounter period is marked by decreased environmental exploration and foraging^2,82,84,85^, a post-encounter period with thigmotaxis and freezing^86,87^, and a circa-strike period with large bursts of activity and aggression^88,89^. Taken together, these findings suggest that while individual behaviors within the defensive repertoire may be context-specific, defensive states across contexts share core principles that govern the coordination of defensive behavior.

In the results presented here, we identify a role for the dBNST in stress-induced aggression. Previous work by Blanchard and Blanchard defined two distinct forms of aggression: offensive (proactive) and defensive (reactive)^90–92^. We found that attacks provoked by increased conspecific threat were primarily frontal and retaliatory, whereas attacks induced by stress were primarily subject-initiated and focused on the rear and sides of the conspecific. This suggests that while mice paired with a threatening intruder exhibited reactive aggression, stress- and ChR2-induced aggression was primarily proactive. Thus, our work largely implicates the dBNST in proactive, offensive aggression. Importantly, our data cannot distinguish among the different forms of proactive aggression previously reported^10–12,18,20,21,26,69,93–101^. Future studies are warranted to determine whether forms of proactive aggression produced by distinct experiences are phenotypically similar and share convergent biological mechanisms, or are biobehaviorally distinct.

Recent work has identified the BNST as a preferential mediator of uncertain threat^70,102,103^. This work is consistent with our findings, wherein forced social interaction creates a similarly ambiguous scenario in which the conspecific represents an uncertain threat. Therefore, it is possible that the BNST is preferentially recruited when stimuli represent an ambiguous threat, regardless of the context or type of stimuli presented. This suggests a broader role for the BNST as a threat integrator, capable of motivating defensive behavior under variable or uncertain threat conditions.

Our data extend previous work, which identifies BNST CRH signaling as a modulator of social approach^52^, but suggest a novel role for Tac2-expressing dBNST neurons. While prior work has established a role for Tac2 signaling in fear learning and expression^18,56–58^, this is the first study to implicate Tac2-expressing dBNST neurons in social avoidance and footshock-induced aggression. Interestingly, this raises the possibility that distinct forms of aggression may be mediated by distinct neurobiological mechanisms^104^.

The behavioral contributions of neuropeptide-expressing cells have been well established in a variety of brain regions and contexts ^18,43,105–108^. However, the functional impact of neuropeptide release on behavior has been more difficult to disentangle, in part because most neuropeptidergic cell populations express multiple neuropeptides and/or neurotransmitters^18,109,110^, and the ability to selectively release one but not the other – with temporal precision in freely behaving animals – has remained elusive. Here, we developed two novel caged peptides, enabling us to assess the behavioral impact of these neuropeptides, individually and collectively. These represent the first caged variants of NkB and CRH, allowing for light-controlled release in an awake, behaving animal. Importantly, this study represents the first development of a photocaged CRH, distinct from existing photoaffinity CRF probes, and at 41 residues it is substantially larger than any neuropeptide previously photoreleased in a behaving animal, where published caged peptides have been generally limited to under 20 amino acids ^111,112^. While recent advances have allowed for the study of peptide co-expressing cell populations^113,114^, this study is the first to use photocaged peptides to examine the behavioral function of neuropeptide co-transmission. Building on this technical advance, we discovered that the release of CRH and NkB must converge to drive increases in social avoidance. Our findings suggest an important, unique role for neuropeptide co-expressing populations and may help to motivate future pharmacotherapies that simultaneously target multiple neuropeptide signaling pathways.

## RESOURCE AVAILABILITY

### Lead contact

Requests for further information, resources, and reagents should be directed to the lead contact, Moriel Zelikowsky.

### Materials availability

All items described here are commercially available or open source, with some exceptions. The CRH-flp mouse line was generated from mice donated by the Tom Kash lab. Optopharmacological tools were developed and tested by the Ismail Ahmed lab. Resources generated in-house may be requested.

## ACKNOWLEDGEMENTS

We thank Dr. Thomas Kash for generously providing the CRH-Flp mouse line; the University of Utah Cell Imaging Core for use of the Zeiss 700 Confocal Microscope; the Megan Williams Lab at the University of Utah for use of their Zeiss 710 Confocal Microscope; and the University of Utah Machine Shop for building the Resident Intruder assay boxes.

## AUTHOR CONTRIBUTIONS

Conceptualization, M.A.C. and M.Z.; investigation, M.A.C., A.M., W.X., B.T., N.P., L.M., C.R.F., L.G., I.A., and M.Z.; writing, M.A.C. and M.Z. with input from all authors; resources, I.A. and M.Z.; supervision, I.A. and M.Z.

## DATA AND CODE AVAILABILITY

We have made all analysis code for the figures in this paper available on the Zelikowsky lab GitHub (https://github.com/ZelikowskyLab/zlab_bnst/).

## MATERIALS AND METHOD

### Key resources table

| REAGENT or RESOURCE | SOURCE | IDENTIFIER |
|---|---|---|
| Bacterial and virus strains |  |  |
| pAAV5-hSyn-hChR2(H134R)-EYFP | Addgene | https://www.addgene.org/26973/ |
| pAAV5-Ef1a-DIO hChR2(E123T/T159C)-EYFP | Addgene | https://www.addgene.org/35509/ |
| AAV8-nEF-Con/Fon-ChR2-EYFP | Addgene | https://www.addgene.org/137142/ |
| pAAV1.Syn.GCaMP6f.WPRE.SV40 | Addgene | https://www.addgene.org/100837/ |
| AAV2-hSyn-hM4D(Gi)-mCherry | Addgene | https://www.addgene.org/50475/ |
| Chemicals, peptides, and recombinant proteins |  |  |
| Caged NkB | Ismail Ahmed | n/a |
| Caged CRH | Ismail Ahmed | n/a |
| Urocortin (I) | Phoenix Peptide | https://phoenixpeptide.com/products/urocortin-rat-mouse/ |
| Neurokinin B | Tocris | https://www.tocris.com/products/neurokinin-b-human-porcine_1582#product-details |
| Critical commercial assays |  |  |
| RNAscope™ Multiplex Assay | ACD Biotechne | https://acdbio.com/rnascope-multiplex-fluorescent-v2-assay |
| RNAscope™ Probes Mm-Fos-C2/C3, Mm-Tac2, Mm-Crh-C2, Mm-Oxtr, Mm-AVP | ACD Biotechne | https://acdbio.com/catalog-probes |
| Opal 520, 570, 620, and 690 reagents | Akoya Biosciences | https://www.quanterix.com/spatial-assay-kits-and-reagents/?s=opal+reagent+pack |
| Experimental models: Organisms/strains |  |  |
| C57BL/6J mice | Charles River Laboratories | 027<br>https://emodels.criver.com/search?species=Mouse |
| BALB/c mice | Charles River Laboratories | 028<br>https://emodels.criver.com/search?species=Mouse |
| C57BL/6 Tac2-Cre line | Bred in-house with Tac2-Cre lineage from Jackson Labs | https://www.jax.org/strain/021878 |
| Teets Cold Cure Dental Cement (powder & liquid) | A-M systems | https://www.a-msystems.com/p-180-teets-cold-cure-dental-cement.aspx?srsltid=AfmBOorc-yZzkxN6qLrA4ofkhqTm9mY_zqZMdBMd0f6NOUtILLlVAEJg |
| Dental cement – “C” Universal TBB catalyst | Parkell | https://www.parkell.com/C-B-Metabond-Quick-Adhesive-Cement-System |
| Dental cement – “B” Quick Base for C&B metabond | Parkell | https://www.parkell.com/C-B-Metabond-Quick-Adhesive-Cement-System |
| Dental cement – “A” Radiopaque L-powder For C&B metabond #S396 | Parkell | https://www.parkell.com/C-B-Metabond-Quick-Adhesive-Cement-System |
| Ceramic mixing dish | Parkell | https://www.parkell.com/c-b-metabond_5 |
| Dental drill | Drill Bit City | https://drillcity.store.turbify.net/6012flle.html |
| Basler GigE camera acA1300-60gc | Noldus | https://my.noldus.com/shared/knowledge-base/answer/256 |
| Fear conditioning chamber | Med Associates Fear Chamber | https://med-associates.com/product/aversive-stimulator-scrambler-module/ |
| ProView™ Integrated Lens 0.6mm x 7.3mm #1050-004413 | Bruker | https://store.bruker.com/products/proview-integrated-lens?variation=0.6%2520mm%2520diameter%252C%25207.3%2520mm%2520length |
| nVue #1000-005596 | Bruker | https://inscopix.com/nvue-system/ |
| nVision | Bruker | https://inscopix.com/nvision-system/ |
| Commutator #1000-005088 | Bruker |  |
| DFC_200/240-0.22_5mm_DF1.7_FLT<br>Dual Fiberoptic Cannula | Doric | https://neuro.doriclenses.com/products/dual-fiber-optic-cannulas |
| SBP(2)_200/240/900-0.22_1.52m_FCM-DF1.7<br>Splitter Branching Patchcord | Doric | https://neuro.doriclenses.com/products/splitter-branching-fiber-optic-patch-cords |
| SLEEVE_ZR_2.5<br>Zirconia Sleeve 2.5mm | Doric | https://neuro.doriclenses.com/products/mating-sleeves |
| CAP_Ferrule_2.5<br>Ferrule 2.5 Cap | Doric | https://neuro.doriclenses.com/products/dust-caps?_pos=2&_sid=bfb413aa8&_ss=r |
| OTPG_4<br>Optogenetics TTL Pulse Generator - 4 channels | Doric | https://neuro.doriclenses.com/products/otpg |
| LDFLS_450/075<br>Single LD Fiber Light Source: 450 nm, 75 mW | Doric | https://neuro.doriclenses.com/products/laser-diode-fiber-light-source |
| OmFC_MF1.25_400/470-0.37_7.0mm_FLT_6.8mm_PLGS | Doric | https://neuro.doriclenses.com/products/multiple-fluid-injections-cannulas |
| FI_OmFC-ZF_140/190_7.1mm | Doric | https://neuro.doriclenses.com/products/multiple-fluid-injections-cannulas |
| PLG_OmFC_SS205_6.9 | Doric | https://neuro.doriclenses.com/products/multiple-fluid-injections-cannulas |
| Tubing_BTCOEX_25Ga_clear (2 meters) | Doric | https://neuro.doriclenses.com/products/multiple-fluid-injections-cannulas |
| Teets Cold Cure Dental Cement (powder & liquid) | A-M systems | https://www.a-msystems.com/p-180-teets-cold-cure-dental-cement.aspx?srsltid=AfmBOorc-yZzkxN6qLrA4ofkhqTm9mY_zqZMdBMd0f6NOUtILLlVAEJg |
| Dental cement – “C” Universal TBB catalyst | Parkell | https://www.parkell.com/C-B-Metabond-Quick-Adhesive-Cement-System |
| Dental cement – “B” Quick Base for C&B metabond | Parkell | https://www.parkell.com/C-B-Metabond-Quick-Adhesive-Cement-System |
| Dental cement – “A” Radiopaque L-powder For C&B metabond #S396 | Parkell | https://www.parkell.com/C-B-Metabond-Quick-Adhesive-Cement-System |
| Ceramic mixing dish | Parkell | https://www.parkell.com/c-b-metabond_5 |
| Dental drill | Drill Bit City | https://drillcity.store.turbify.net/6012flle.html |
| Basler GigE camera acA1300-60gc | Noldus | https://my.noldus.com/shared/knowledge-base/answer/256 |
| Fear conditioning chamber | Med Associates Fear Chamber | https://med-associates.com/product/aversive-stimulator-scrambler-module/ |
| ProView™ Integrated Lens 0.6mm x 7.3mm #1050-004413 | Bruker | https://store.bruker.com/products/proview-integrated-lens?variation=0.6%2520mm%2520diameter%252C%25207.3%2520mm%2520length |
| nVue #1000-005596 | Bruker | https://inscopix.com/nvue-system/ |
| nVision | Bruker | https://inscopix.com/nvision-system/ |
| Commutator #1000-005088 | Bruker |  |
| DFC_200/240-0.22_5mm_DF1.7_FLT<br>Dual Fiberoptic Cannula | Doric | https://neuro.doriclenses.com/products/dual-fiber-optic-cannulas |
| SBP(2)_200/240/900-0.22_1.52m_FCM-DF1.7<br>Splitter Branching Patchcord | Doric | https://neuro.doriclenses.com/products/splitter-branching-fiber-optic-patch-cords |
| SLEEVE_ZR_2.5<br>Zirconia Sleeve 2.5mm | Doric | https://neuro.doriclenses.com/products/mating-sleeves |
| CAP_Ferrule_2.5<br>Ferrule 2.5 Cap | Doric | https://neuro.doriclenses.com/products/dust-caps?_pos=2&_sid=bfb413aa8&_ss=r |
| OTPG_4<br>Optogenetics TTL Pulse Generator - 4 channels | Doric | https://neuro.doriclenses.com/products/otpg |
| LDFLS_450/075<br>Single LD Fiber Light Source: 450 nm, 75 mW | Doric | https://neuro.doriclenses.com/products/laser-diode-fiber-light-source |
| OmFC_MF1.25_400/470-0.37_7.0mm_FLT_6.8mm_PLGS | Doric | https://neuro.doriclenses.com/products/multiple-fluid-injections-cannulas |
| FI_OmFC-ZF_140/190_7.1mm | Doric | https://neuro.doriclenses.com/products/multiple-fluid-injections-cannulas |
| PLG_OmFC_SS205_6.9 | Doric | https://neuro.doriclenses.com/products/multiple-fluid-injections-cannulas |
| Tubing_BTCOEX_25Ga_clear (2 meters) | Doric | https://neuro.doriclenses.com/products/multiple-fluid-injections-cannulas |
| CAP_Ferrule_1.25 | Doric | https://neuro.doriclenses.com/products/dust-caps |
| SLEEVE_ZR_1.25 | Doric | https://neuro.doriclenses.com/products/mating-sleeves |
| MFP_400/440/900-0.37_1.5m_SMA-MF1.25 | Doric | https://neuro.doriclenses.com/collections/all/products/attenuating-mono-fiber-optic-patch-cords |

### Animals

Wild-type C57BL/6N male and female mice and BALB/C or CD-1 intruders (male and female) were obtained from Charles River (7–10 weeks of age). For Cre-dependent viral manipulation experiments, we used the Tac2-IRES-Cre strain 78 and the CRH-IRES-Cre strain (Jackson labs), which were backcrossed to C57BL/6N at the University of Utah animal facility. The double-transgenic Tac2-Cre;CRH-Flp line was a cross between our heterozygous Tac2-Cre line and a homozygous CRH-Flp line, which was bred from CRH-Flp mice gifted to us by the Kash Lab (University of North Caroline-Chapel Hill). Mice were housed and maintained on a reverse 12-hr light-dark cycle with food and water ad libitium. All behavior testing was performed during the dark cycle when the mice were between 12-16 weeks of age. Experimental manipulations and animal care were performed following the National Institutes of Health Guide for Care and Use of Laboratory Animals and approved by the University of Utah Institutional Animal Care and Use Committee.

### Footshock

Stress pretreatment and testing occurred in Med Associates behavioral testing chambers. Each chamber was equipped with an infrared camera, speaker for tone delivery, shock scrambler, and fluorescent and infrared light sources. The behavioral testing chambers in each testing room were controlled by a PC using Med Associates Video Freeze software, which also automatically scored the animal’s motion and freezing during the test session. A mouse is considered freezing when an image change is registered at less than 30 pixels for at least 1 second. Any baseline pixel change due to mechanical operation of the chamber or camera is measured before the animal’s entry and subtracted from the measurement during the trial. All mice were moved into individual cages two days prior to stress pretreatment. Stress pretreatment included 10, 1-second, 1mA un-signaled footshocks pseudo-randomly distributed over a 60-minute session in a novel context (Context A)^21^. Control mice were exposed to the same context for sixty minutes but received no footshock.

### Resident Intruder

Testing for aggression using the resident intruder assay proceeded as previously described ^18,64^. Briefly, experimental mice (“residents”) were transported via cart from the vivarium to the behavioral testing suite and allowed to acclimate for at least one hour. At the time of testing, mice were transported in their homecage to a novel behavior testing room, from an adjacent “holding” room. Homecages were then slotted into a customized behavioral chamber lit with infrared lights and equipped with an infrared video camera placed above the center of the chamber, to allow for behavior recording with a top view of the behaving animals. Video was acquired using Media Recorder software (Noldus, 30ms frame rate). Following a two-minute baseline period, an unfamiliar male BALB/c, or CD-1, mouse (“intruder”), age and sex matched, was placed in the homecage of the resident for 10 minutes, and mice were allowed to freely interact. Group-housed BALB/c males and females were used as intruders because they are a relatively non-aggressive strain, thereby reducing any intruder-initiated fighting. CD-1s were used as a comparator due to the strain naturally exhibiting more frequent instances of aggression. Behavior videos were hand-annotated by an observer blind to experimental conditions (Observer, Noldus).

### RNAscope (fluorescent in situ hybridization)

For cFos RNAscope™ experiments, mice were anesthetized using isoflurane (4–5%), decapitated, and brains were extracted 30 minutes from the start of the test phase of the RI assay. Brains were placed in cold 2-methylbutane (Sigma-Aldrich, M32631–4L) for approximately 10 seconds or until frozen, then wrapped in foil and stored at −80°C for cryo-sectioning. 20μm sections were taken and mounted directly onto slides (SuperFrost PLUS Adhesion slide, Electron Microscopy Sciences, catalog #: 71869–11). Slides were stored in airtight containers at −80°C for up to four months before the RNAscope™ assay was performed. The RNAscope™ assay was performed according to the manufacturer’s instructions ^115^ (Advanced Cell Diagnostics). The following probes (ACDBio) were used: Tac2, Crf, cFos, AVP, OXTR. The slides were then imaged on a Zeiss 700/710 Confocal within a week of the assay.

### Surgical Procedures

Mice were anesthetized in an induction chamber using 4-5% isoflurane. Mice were maintained at 1.5-2.5% isoflurane throughout stereotaxic surgery (Kopf Instruments, California, USA). Ophthalmic ointment was applied to both eyes after stereotaxic mounting to prevent them from drying during surgery. A topical hair removal cream was used to remove hair from the scalp, and the surgical area was cleaned 3 times with isopropyl alcohol and betadine. Subcutaneous injection of buprenorphine (3.25 mg/kg) was given prior to any incisions as an analgesic. A small incision was made to expose the skull and the skull was leveled between bregma and lambda. All coordinates are in relation to bregma (in mm). Bilateral or unilateral (side counterbalanced) injections were performed at AP: +0.5, ML: +/-0.85, DV: -4.1. Virus was backfilled into a Hamilton syringe and pressure injections of 200-500 nL were made at a rate of 50-100 nL/minute using a nanoliter injector controlled by an ultra microsyringe pump (Micro4, World Precision Instruments). The syringe remained in place for 3 minutes following injections to allow for full diffusion of virus and to reduce backflow up the injection tract. For optogenetic experiments, bilateral holes were drilled above the site of viral injection. In microendoscope and uncaging experiments, craniotomies were created using a dental drill. Fiber optic cannula or integrated GRIN lenses were then lowered to .1-.15mm above the injection site. After injection and lowering of the cannula or lens, an anchor screw was added into the skull and implants were stabilized with dental cement. Mice were given at least 3 weeks for viral expression and surgery recovery.

### Microendoscope Imaging

c57BL/6 wild-type mice were unilaterally injected (side counterbalanced) with 500 nL/side of AAV1-hSyn-GCaMP6f.WPRE virus and a Bruker Pro-View Integrated GRIN Lens (0.6mmx7.3mm) was implanted 0.15 mm above the injection site. Mice were allowed 6 weeks for recovery and viral expression prior to testing. Immediately prior to testing, mice were attached to a microendoscope (Bruker nVue) wired to a commutator (Bruker) that was connected to a Data Acquisition System (DAQ box). Synced videos were captured using the nVision system. All mice were habituated to the tether during 3, 20-minute sessions prior to the testing day. The resident intruder protocol was identical to that used in previous testing. After behavior, brains were extracted, post-fixed in 4% paraformaldehyde, sliced in 40-micron sections, dry mounted onto slides, stained with DAPI, and cover slipped. A Zeiss 700/710 confocal microscope was used to take 10x images for confirmation of virus and lens placement. Behavior videos were converted to .mp4 files using the Inscopix Data Processing Software. Videos were tracked and hand-scored as described above. Data were analyzed and graphed using GraphPad Prism, as well as custom code (https://github.com/ZelikowskyLab/zlab_bnst/).

### Optogenetics

To pan-neuronally activate the dBNST, c57BL/6 wild-type mice were bilaterally injected with 200 nL/side of AAV5-Ef1a-ChR2-EYFP virus. For genetically-targeted CRH+ and Tac2+ cell experiments, AAV5-Ef1a-DIO-ChR2-EYFP was injected into CRH-Cre and Tac2-Cre mice, respectively. For the experiment targeting the CRH∩Tac2+ cell population, AAV8-nEF-Con/Fon-ChR2-EYFP was injected into double-transgenic Tac2-Cre;CRH-Flp mice. A fiber optic cannula (Doric) was implanted in the same surgery 0.1mm above the viral injection site. Mice were allowed 3-4 weeks for recovery and viral expression prior to testing.

Immediately prior to testing, mice were briefly anesthetized to connect the fiber-optic patch cord to the implanted cannula (Doric). Mice were allowed at least 10 minutes to fully recover prior to the beginning of the resident intruder session, at which point cages were placed within the resident intruder testing box and patch cords were linked to the laser controller via a rotary joint (450 nm, Doric). The RI tests began with a two-minute baseline period, where the experimental mouse remained alone in its home cage. This was followed by a two-minute social baseline phase with the laser off, then a twelve-minute test phase with alternating light off/on phases, each lasting three minutes. 450 nm light was delivered in 5ms, 20 Hz pulse trains at an intensity of 5 mW (measured at the fiber tip). After behavior, brains were extracted, and histologies were performed as described above.

### Photocaged Peptides and Agonist Infusion

Optical fiber Multiple Fluid Injection Cannulas (OmFC, Doric) were implanted unilaterally (side counterbalanced) above the dBNST in c67BL/6 wild-type mice, and mice were allowed to recover for four weeks. Prior to testing, mice were briefly anesthetized to connect the fiber optic patch cord and internal cannula. 1 nmol in 500 nL of cCRH (10 μg/μL), cNkB (2.42 μg/μL), a mix of both, or vehicle was infused at a rate of 100 nL/min using a nanoliter injector controlled by an ultra microsyringe pump (Micro4, World Precision Instruments). The internal cannula remained in place for 3 minutes following injections to allow for full diffusion of the drug and to reduce backflow up the guide cannula. Mice were then immediately transferred to the resident intruder apparatus and patch cords were connected to the LED controller. The RI tests began with a two-minute baseline period, where the experimental mouse remained alone in its home cage. This was followed by a two-minute social baseline phase with the laser off, then a twelve-minute test phase with alternating light off/on phases, each lasting six minutes. 365 nm light was delivered in 500ms, 1 Hz pulse trains at an intensity of 5 mW (measured at the fiber tip).

For the infusion of Nk3R and CRHR agonists, NkB and Ucn1, wild-type mice were implanted with a guide cannula (Plastics One) unilaterally (side counterbalanced) above the dBNST, and allowed to recover for three weeks prior to testing. Infusions of Ucn1 (500 nL, 200 nM) and NkB (500 nL, 50 μM) were identical to those described above. Mice were then immediately transferred to the resident intruder apparatus and testing commenced. After behavior, brains were extracted, and histologies were performed as described above.

### Behavioral Analysis

All behavior was manually scored by a trained observer, blind to the experimental conditions, using Noldus Observer. Social behavior was assessed individually as well as binned into three primary categories (“defensive nodes”): (1) aggression (attack, barbering, dominance mounting, chasing, tail-rattling), (2) social avoidance (escape, freezing, social freezing, thigmotaxis, digging), and (3) prosocial behavior (investigation of head, body, anogenital region, or tail; allogrooming).

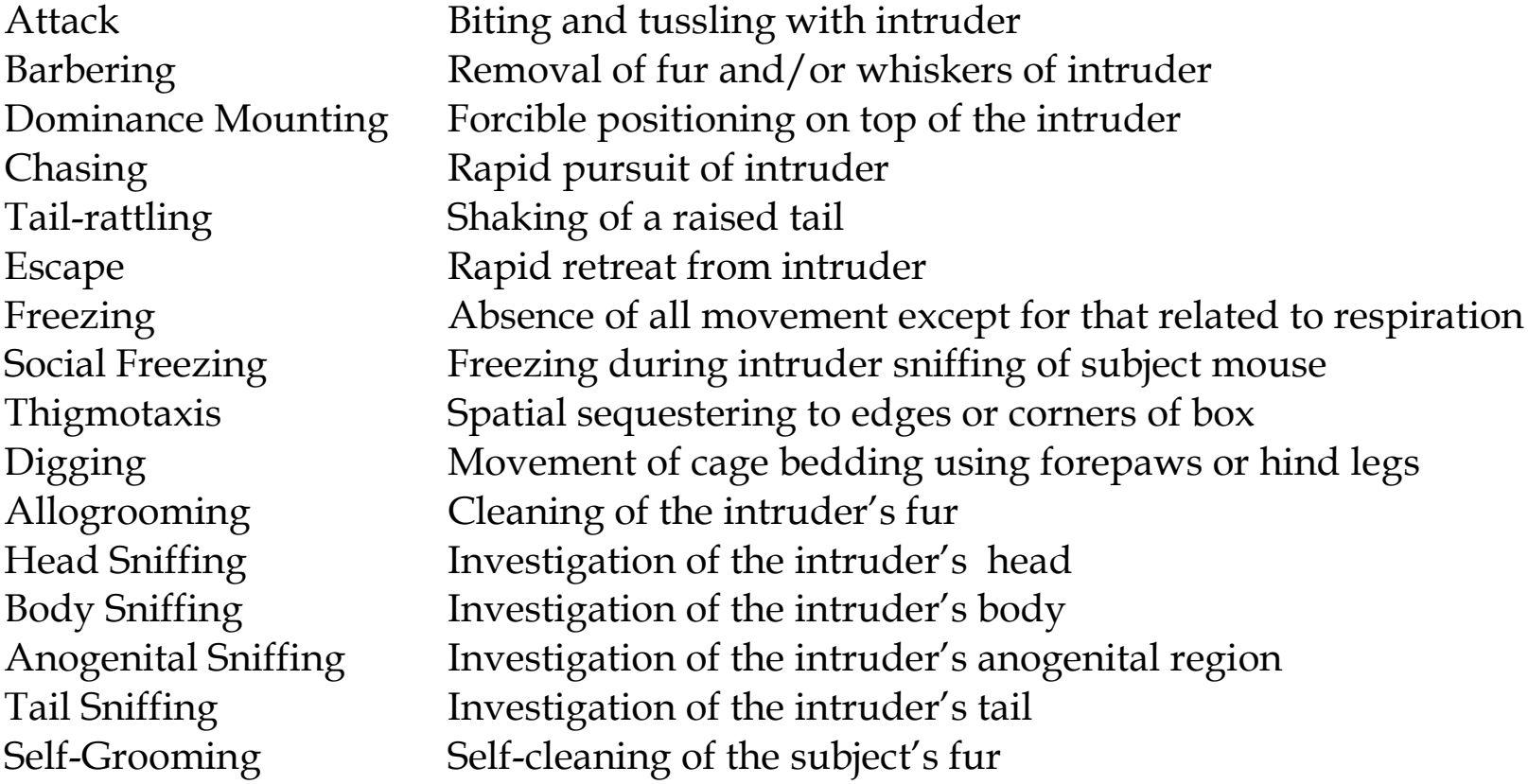

### Lag-Sequential Analysis

Lag-sequential analysis was performed using the Noldus built-in tool, with a state lag of +1. To determine whether specific behavioral transitions occurred more or less frequently than expected by chance, we calculated adjusted residuals for each cell of the lag-1 transition frequency matrix^65,66^. For each transition from antecedent behavior A to consequent behavior B, the expected frequency under the null hypothesis of independence was calculated as E(AB) = (f(A) × f(B)) / N, where f(A) and f(B) are the total frequencies of A as an antecedent and B as a consequent, respectively, and N is the total number of transitions in the matrix. The adjusted residual (z) for each cell was then computed as z(AB) = [f(AB) − E(AB)] / √[E(AB)(1 − p(A))(1 − p(B))], where f(AB) is the observed frequency of the A→B transition and p(A) and p(B) are the marginal probabilities f(A)/N and f(B)/N. Adjusted residuals are approximately normally distributed, allowing transitions to be evaluated against the standard normal distribution; values of |z| ≥ 1.96 were considered statistically significant (p < .05). Positive values indicate transitions occurring more frequently than expected by chance (excitatory associations), whereas negative values indicate transitions occurring less frequently than expected (inhibitory associations).

### Postural Data Collection and Analysis

#### UMAP of resident intruder behavior

Animals’ 2d position coordinates, in centimeters, were exported from Ethovision. Large jumps in tracking were smoothed with a custom function that identified large body point displacements that would require >60 cm/s movement and removed them. These missing data points were interpolated using the mouse’s center-tracking point, and its nose and tail were interpolated relative to its center point. UMAP used 33 features extracted over the entirety of the resident intruder interaction session. Features were extracted from Ethovision mouse tracking data (x and y coordinates in centimeters) including:

|  |  |  |
|---|---|---|
| Resident tail velocity | Resident center velocity | Resident nose velocity |
| Intruder tail velocity | Intruder center velocity | Intruder nose velocity |
| Resident tail acceleration | Resident center acceleration | Resident nose acceleration |
| Intruder tail acceleration | Intruder center acceleration | Intruder nose acceleration |
| Resident body angle | Intruder body angle | Relative head angle |
| Intermouse distance nose- nose | Intermouse distance nose-center | Intermouse distance nose-tail |
| Intermouse velocity nose- nose | Intermouse velocity nose- center | Intermouse velocity nose- tail |
| Intermouse radial velocity nose-nose | Intermouse radial velocity nose-center | Intermouse radial velocity nose-tail |
| Intermouse radial acceleration nose- nose | Intermouse radial acceleration nose- center | Intermouse radial acceleration nose-tail |
| Intruder nose radial velocity | Resident nose radial velocity | Resident nose relative to intruder x |
| Intruder nose-tail distance | Resident nose-tail distance | Resident nose relative to intruder y |

Tracking data was then aligned to scored behavioral epochs of social interaction and all frames within these behavioral epochs were included in the analysis. We fit UMAP with the parameters: (n_neighbors: 50 min_dist: 0.001, metric: euclidean). Each timeframe was visualized in UMAP space (first two dimensions), binned into a 200 x 200 grid, and smoothed with a gaussian filter with a window of 3 bins. These smoothed data were plotted as density in the 2d UMAP space (Figure 1N-O, S1G) from all groups. Watershed was applied to the inverted density to identify borders between dense clusters of behavioral frames, and seeded with n_clusters= 22 clusters and compactness=0.05.

#### PCA of Attack Bouts

The resident’s spatial paths (x and y coordinates relative to a north-facing intruder mouse) for the period of 2s (60 data points each) prior to each attack were extracted from Ethovision tracking data as described above. Additional features extracted per frame were the velocity of each mouse (resident and intruder, 120 points, positive=approach) and the relative facing angle (cos and sin angle, 60 points each) of the resident mouse’s heading to the intruder mouse. Each of the 193 bouts thus had 360 features, which were z-scored across bouts. PCA was fit on this normalized 193×360 data matrix using sci-kit learn’s PCA function. Each bout’s score on a PC is its projection on that component. Figure 3K plots PC1 scores in units of standard deviation across bouts. To calculate the distance in low dimensional space scores of the first 10 PCs for each bout were used to quantify the Mahalanobis distance between each pair of bouts. For each pair of mice (n=20 - 30 pairs of mice across groups), this average distance between bouts was calculated (Figure 3J). Finally, similar to above, watershed clusters were visualized over the binned (50 bins) and a Guassian smoothed (2 bins) density heatmap of all PC1-PC2 scores. Watershed was seeded with n_clusters=6 and compactness=0.001.

#### Miniscope image processing

In vivo imaging data were acquired from the Bruker Inscopix nVue system, at a frame rate of 30 Hz. Images were downsampled 2x and bandpass filtered in IDPS preprocessing software, then exported as multipage tif images, to be processed using custom python scripts. Images were split into smaller files (∼10k frames each) for motion correction and CNMF-E ROI extraction. Suite2p’s motion correction was used and CNMF-E was used to extract cell ROIs. Manual validation of ROIs was performed by plotting the ROI contour over the correlation image in addition to its raw fluorescence trace from CNMF-E.

#### Single cell tuning

First, behaviors were assigned to their respective categories (Social Avoidance, Prosocial, Aggression, and Non-social). The Non-social category included all timepoints in the 2 minute baseline prior to intruder entry as well as un-scored behavior epochs between other social or avoidant behaviors. To identify cells tuned to each category of behavior, dF/F traces were z-scored and the mean normalized activity within each behavior category was calculated. This value was compared to a null distribution generated by circularly shifting activity traces 1000 times (shifts were random uniformly sampled between 1 and the session length) and the mean statistic was calculated again each for shuffle using the same (unshifted) behavior epochs. Tuning strength was expressed as a z-score relative to the null distribution mean and significance was assessed with a two-sided permutation test (p<0.05). Cells with z>0 and p<0.05 were considered positively tuned (excited) while cells with z<0 and p<0.05 were considered inhibited by that behavior.

#### Decoding analysis

To test if we could predict behavior state from dBNST activity, we trained decoders on each animal’s population activity. A separate decoder was fit to each session individually (R1 and R2) for each mouse and only the period after introduction of the intruder mouse was used in the analysis. Activity was first binned into 200 ms bins and z-scored. Time bins within behavioral bouts were assigned to each behavior node based on the behavior that occupied the most time within it. We used L2-regularized logistic regression (scikit-learn’s LogisticRegression, C=0.001, class_weight = balanced, to account for uneven occupancy of behavior nodes).

Decoders classified either 2 (prosocial vs social avoidance) or 3 (prosocial vs social avoidance vs aggression) behavior nodes, depending on whether mice displayed aggression in the session and whether at least 20s/5 bouts of each behavior were present. Predicted behaviors for each time bin were generated using 5-fold cross-validation, where each fold contained ∼80% of time bins from each behavior node (implemented with scikit-learn’s StratifiedKFold), and bouts were not split across different folds. The remaining ∼20% of time bins were held out as test data and long bouts were cut off at 5s so that one long bout didn’t dominate the training data for a given node. Performance was assessed with balanced accuracy on the held-out time bins, which was compared to a null model where behavior bout labels were randomly shuffled. This shuffle was repeated 1000 times to generate the null distributions for bout-averaged predicted probabilities of the null models (Figure 2N) and balanced accuracy (Figure 2M). For the onset plots (Figure 2N), the probability of each behavior was averaged across bouts and mice; only bouts with 2 s of no other social behavior and at least 0.5 seconds long were used, and thigmotaxis was excluded.

### Development and Validation of Optopharmacological Neuropeptides

#### Automated Peptide Synthesis, Validation and Purification

The photolabile group was synthesized according to a previously published procedure^116^, and characterization data are presented in Figures S5A-C. All peptides were synthesized on Prelude X automated peptide synthesizer (Gyros Protein Technologies) using solid-phase peptide synthesis (SPPS). Deprotection and coupling cycles were performed with nitrogen bubbling, with additional gentle shaking during coupling. All cycles were carried out at room temperature unless otherwise specified. For 25 µmol scale synthesis, each deprotection cycle consisted of 2 consecutive 3 min treatments with 2 mL 20% PIP in DMF, followed by three 30 s washes of 2 mL DMF. Each coupling cycle consisted of 25 min treatment with a mixture of 0.65 mL of 200 mM amino acid in DMF, 0.65 mL 195 mM HATU in DMF, and 0.5 mL 600 mM NMM in DMF, followed by three 30 s washes of 2 mL DMF. 25 µmol scale peptide cleavage was typically cleaved from the resin by treatment with 4 mL of TFA supplemented with 100 µL water and 100 µL TIS for 2.5 h at room temperature with rotisserie mixing. For caged NkB, 40 mg ammonium iodide (NH_4_I) was added to the cleavage cocktail. After cleavage, the solution was added to ∼36 mL ice-cold ethyl ether and incubated at-20 °C for 30 min to precipitate the crude peptide. The solution was then centrifuge at 4,500 rpm, 4 °C for 10 min. The resulting supernatant was decanted, and the crude peptide pellets were washed twice with 20 mL ice-cold ethyl ether and dried overnight in a vacuum desiccator. 25 µmol scale crude peptides were dissolved in 50% MeCN containing 0.1% TFA with vortexing and sonication. The samples were then centrifuged at 4,500 rpm for 10 min before analysis by liquid chromatography–mass spectrometry (LC-MS) and purification by preparative reversed-phase high-performance liquid chromatography (RP-HPLC). 0.1 % formic acid in water (Buffer A) and 0.1% formic acid in MeCN (Buffer B) were used as mobile phases for LC-MS analyses. Mass spectra were obtained on an Agilent 1260 Infinity II diode array detector (200-600 nm). LC-MS methods are described below: Agilent Poroshell 2.7 µm EC-C18 (120 Å, 4.6 × 50 mm); 50 °C; gradient: 0-1 min 5% B, 1-8 min 5-90% B, 8-8.1 min 90-5% B, 8.1-10 min 5% B; flow rate: 0-8 min 0.75 mL/min, 8-8.1 min 0.75-1.0 mL/min, 8.1-10 min 1.0 mL/min; scan range: 400-2,000 m/z; voltage: 50 V. 0.1% TFA in water (Buffer A) and 0.1% TFA in MeCN (Buffer B) were used as mobile phase for preparative RP-HPLC purification. Peptide purifications were performed on an Agilent 1260 Infinity II preparative system. RP-HPLC purification methods: Agilent ZORBAX 5 µm SB-C18 (80 Å, 9.4 × 100 mm); 39 °C; gradient: 0-10 min 10-90% B, 10.0-10.5 min 90-10% B; flow rate: 4 mL/min.

Polystyrene AM RAM resin (0.71 mmol/g) was purchased from RAPP Polymere. Fmoc-L-Asp(OtBu)-OH, Fmoc-L-His(Trt)-OH, Fmoc-L-Phe-OH, Fmoc-L-Val-OH, Fmoc-Gly-OH, Fmoc-L-Leu-OH, Fmoc-L-Glu(OtBu)-OH, Fmoc-L-Pro-OH, Fmoc-L-Ile-OH, Fmoc-L-Ser(tBu)-OH, Fmoc-L-Thr(tBu)-OH, Fmoc-L-Ala-OH, Fmoc-L-Gln(Trt)-OH, Fmoc-L-Asn(Trt)-OH, Fmoc-L-Arg(Pbf)-OH, Fmoc-L-Lys(Boc)-OH, Fmoc-Met-OH were purchased from Gyros Protein Technologies. N,N-Dimethylformamide (DMF, ACS grade), dichloromethane (DCM, ACS grade), methanol (MeOH, ACS grade), trifluoroacetic acid (TFA, HPLC grade) and anhydrous ethyl ether (ACS grade) were purchased from Fisher Scientific. Piperidine (ReagentPlus grade), N-methylmorpholine (NMM, ReagentPlus grade) and triisopropylsilane (TIS, 98%) were purchased from Sigma Aldrich. 1-[Bis(dimethylamino)methylene]-1H-1,2,3-triazolo[4,5-b]pyridinium 3-oxid hexafluorophosphate (HATU, 99%) was purchased from Oakwood Chemical. Acetonitrile (MeCN, HPLC grade), 0.1% formic acid in water (optima LC-MS grade), 0.1% formic acid in acetonitrile (optima LC-MS grade) were purchased from Fisher Scientific. 0.1% TFA in water (HPLC grade) was purchased from Sigma Aldrich.

#### UV-Vis absorption spectroscopy and in vitro uncaging

For UV-Vis absorption measurements, native and photocaged NkB and CRH were prepared at 10 µM in PBS (pH 7.2) containing 1% DMSO. Absorption spectra were recorded from 200 to 600 nm using NanoDrop 2000C spectrophotometer and polystyrene cuvette with an optical path length of 10 mm.

For *in vitro* uncaging, solutions of caged NkB and CRH (10 µM each) were irradiated separately with 365 nm light at an optical power of 3 mW for 30 s, 1 min, 2 min, 3 min, 5 min, or 10 min. Unirradiated samples served as the 0 min controls. Samples were analyzed by LC-MS to monitor the loss of caged NkB and caged CRH and the formation of its corresponding native peptide.

#### Tango assay

β-arrestin recruitment in response to native and caged CRH and NkB was assessed using the Tango assay in HTLA cells. Cells were seeded at 20,000 cells per well in clear-bottom 96-well plates precoated with PDL (100 µg/mL). After 24 hours incubation, cells were transfected with the indicated receptor plasmid (0.25 µg DNA per well) using a calcium-based transfection kit. Following overnight transfection, cells were treated with various concentrations of native CRH, caged CRH, native NkB and caged NkB in a final volume of 100 µL of stimulation medium per well, with each concentration tested in 4 replicates. After overnight ligand exposure, the culture medium was removed and replaced with Bright-Glo reagent diluted 12-fold. Luminescence was measured using PHERAstar FSX.

HTLA cells, a HEK293-derived line stably expressing a tTA-dependent luciferase reporter and a β-arrestin2-TEV protease fusion gene, were kindly provided by Dr. Bryan L. Roth (University of North Carolina), by way of Richard Axel (Columbia University). Cells were cultured in DMEM supplemented with 10% fetal bovine serum, 1% penicillin-streptomycin, 2 µg/mL puromycin and 100 µg/mL hygromycin B, and maintained at 37 °C in a humidified incubator with 5% CO₂. CRHR1-Tango (plasmid#66256), CRHR2-Tango (plasmid#66257) and TACR3-Tango (plasmid #66516) was purchased from Addgene. Dulbecco’s Modified Eagle Medium (DMEM, Catalog 11965092), TrypLE^TM^ express enzyme (Catalog 12605010), Fetal Bovine Serum (premium FBS, Catalog A5670701 and dialyzed FBS, Catalog A3382001), hygromycin B (Catalog 10687010), calcium phosphate transfection kit (Catalog K278001) were purchased from ThermoFisher Scientific. Poly-D-lysine hydrobromide (PDL) and puromycin were purchased from Millipore Sigma. Bright-GloTM luciferase assay system was purchased from Promega (Catalog E2610).

