## Supplemental Figures for "Intersectional neuropeptide signaling in the bed nucleus of the stria terminalis coordinates dissociable nodes of social defense"

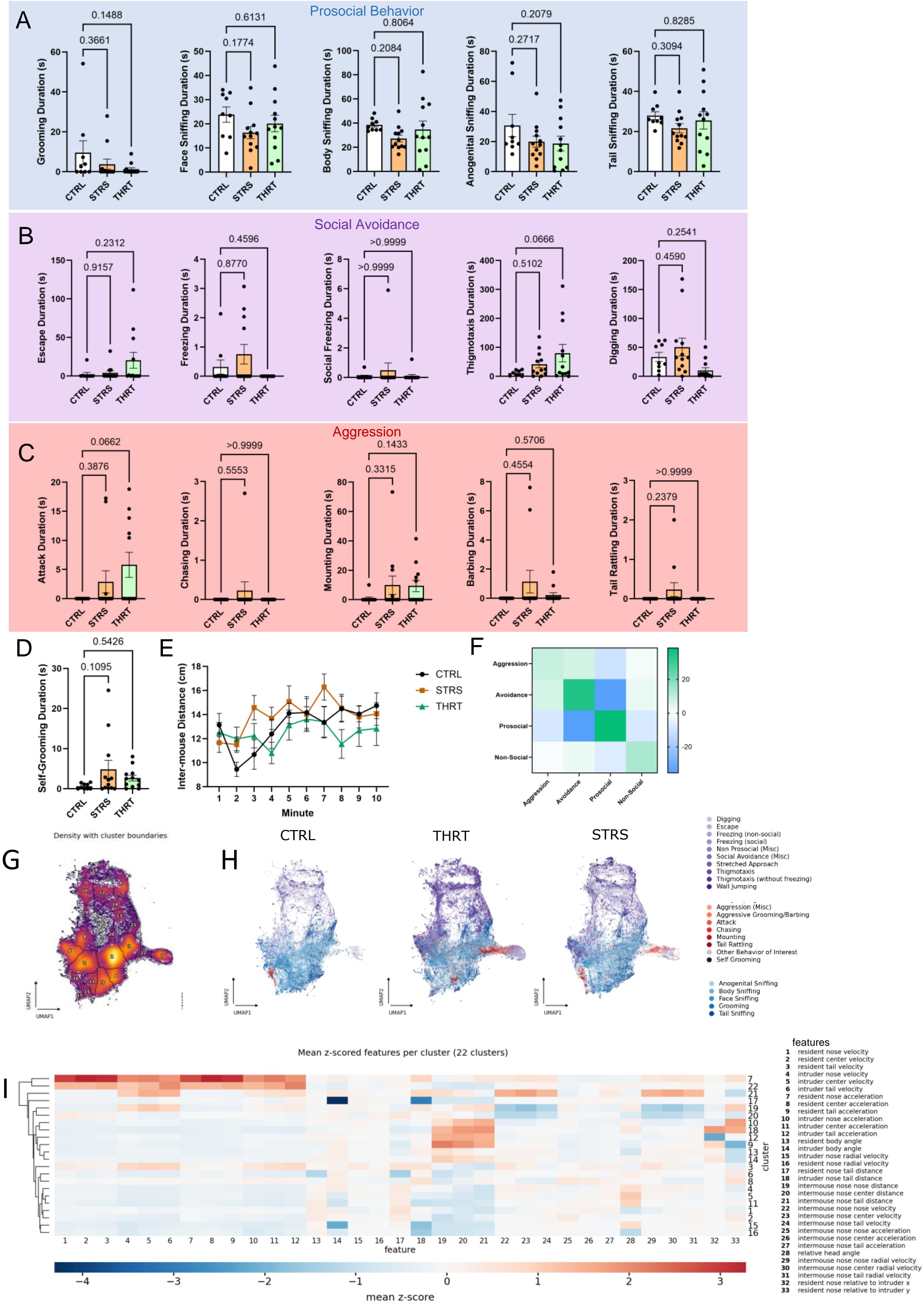

A
Prosocial Behavior
Grooming Duration (s)
0.1488
0.3661
0 20 40 60
CTRL STRS THRT
Face Sniffing Duration (s)
0.6131
0.1774
0 10 20 30 40 50
CTRL STRS THRT
Body Sniffing Duration (s)
0.8064
0.2084
0 20 40 60 80 100
CTRL STRS THRT
Anogenital Sniffing Duration (s)
0.2079
0.2717
0 20 40 60 80
CTRL STRS THRT
Tail Sniffing Duration (s)
0.8285
0.3094
0 20 40 60
CTRL STRS THRT
B
Social Avoidance
Escape Duration (s)
0.2312
0.9157
0 50 100 150
CTRL STRS THRT
Freezing Duration (s)
0.4596
0.8770
0 1 2 3 4
CTRL STRS THRT
Social Freezing Duration (s)
>0.9999
>0.9999
0 2 4 6 8
CTRL STRS THRT
Thigmotaxis Duration (s)
0.0666
0.5102
0 100 200 300 400
CTRL STRS THRT
Digging Duration (s)
0.2541
0.4590
0 50 100 150 200
CTRL STRS THRT
C
Aggression
Attack Duration (s)
0.0662
0.3876
0 5 10 15 20
CTRL STRS THRT
Chasing Duration (s)
>0.9999
0.5553
0 1 2 3
CTRL STRS THRT
Mounting Duration (s)
0.1433
0.3315
0 20 40 60 80
CTRL STRS THRT
Barbing Duration (s)
0.5706
0.4554
0 2 4 6 8
CTRL STRS THRT
Tail Rattling Duration (s)
>0.9999
0.2379
0 1 2 3
CTRL STRS THRT
D
Self-Grooming Duration (s)
0.5426
0.1095
0 10 20 30
CTRL STRS THRT
E
Inter-mouse Distance (cm)
8 10 12 14 16 18
1 2 3 4 5 6 7 8 9 10
Minute
CTRL
STRS
THRT
F
Aggression
Avoidance
Prosocial
Non-Social
Aggression Avoidance Prosocial Non-Social
20
0
-20
G
Density with cluster boundaries
UMAP1
UMAP2
H
CTRL
THRT
STRS
UMAP1
UMAP2
UMAP1
UMAP2
UMAP1
UMAP2
Digging
Escape
Freezing (non-social)
Freezing (social)
Non Prosocial (Misc)
Social Avoidance (Misc)
Stretched Approach
Thigmotaxis
Thigmotaxis (without freezing)
Wall Jumping
Aggression (Misc)
Aggressive Grooming/Barbing
Attack
Chasing
Mounting
Tail Rattling
Other Behavior of Interest
Self Grooming
Anogenital Sniffing
Body Sniffing
Face Sniffing
Grooming
Tail Sniffing
I
Mean z-scored features per cluster (22 clusters)
7 22 21 17 19 20 10 18 12 9 13 14 3 6 8 4 5 11 1 2 15 16
cluster
1 2 3 4 5 6 7 8 9 10 11 12 13 14 15 16 17 18 19 20 21 22 23 24 25 26 27 28 29 30 31 32 33
feature
−4 −3 −2 −1 0 1 2 3
mean z-score
features
1 resident nose velocity
2 resident center velocity
3 resident tail velocity
4 intruder nose velocity
5 intruder center velocity
6 intruder tail velocity
7 resident nose acceleration
8 resident center acceleration
9 resident tail acceleration
10 intruder nose acceleration
11 intruder center acceleration
12 intruder tail acceleration
13 resident body angle
14 intruder body angle
15 intruder nose radial velocity
16 resident nose radial velocity
17 resident nose tail distance
18 intruder nose tail distance
19 intermouse nose nose distance
20 intermouse nose center distance
21 intermouse nose tail distance
22 intermouse nose nose velocity
23 intermouse nose center velocity
24 intermouse nose tail velocity
25 intermouse nose nose acceleration
26 intermouse nose center acceleration
27 intermouse nose tail acceleration
28 relative head angle
29 intermouse nose nose radial velocity
30 intermouse nose center radial velocity
31 intermouse nose tail radial velocity
32 resident nose relative to intruder x
33 resident nose relative to intruder y

**Figure Supplement 1.** (A) There were no statistically reliable group differences for individual prosocial behaviors, but all behaviors trended toward a decrease in STRS and THRT groups, compared to CTRL (One-way ANOVA, Tukey post hoc test). (B) There were no statistically-reliable group differences for individual social avoidance behaviors that survived multiple comparison corrections, but all behaviors trended toward an increase in STRS and THRT groups, compared to CTRL (One-way ANOVA, Tukey post hoc test). (C) There were no statistically-reliable group differences for individual aggression behaviors, but all behaviors trended toward an increase in STRS and THRT groups, compared to CTRL (Kruskal-Wallis, Dunnett post hoc test). (D) There was not a statistically-reliable group difference in the amount of time spent self-grooming (One-way ANOVA, Tukey post hoc test). (E) Intermouse distance trends toward greater in STRS and THRT conditions during the first few minutes when compared to CTRL mice (Mixed design ANOVA). (F) Matrix showing average adjusted residual score between behavior nodes. Mean ± SEM. (G) UMAP of all frames across groups colored by density with watershed clusters overlaid. (H) UMAP of each individual group’s data colored by behavior nodes (purples = social avoidant, blues = prosocial, red = aggressive). (I) Heatmap of z-scored features across all clusters. The dendrogram indicates hierarchical clustering of the clusters using Euclidean distance.

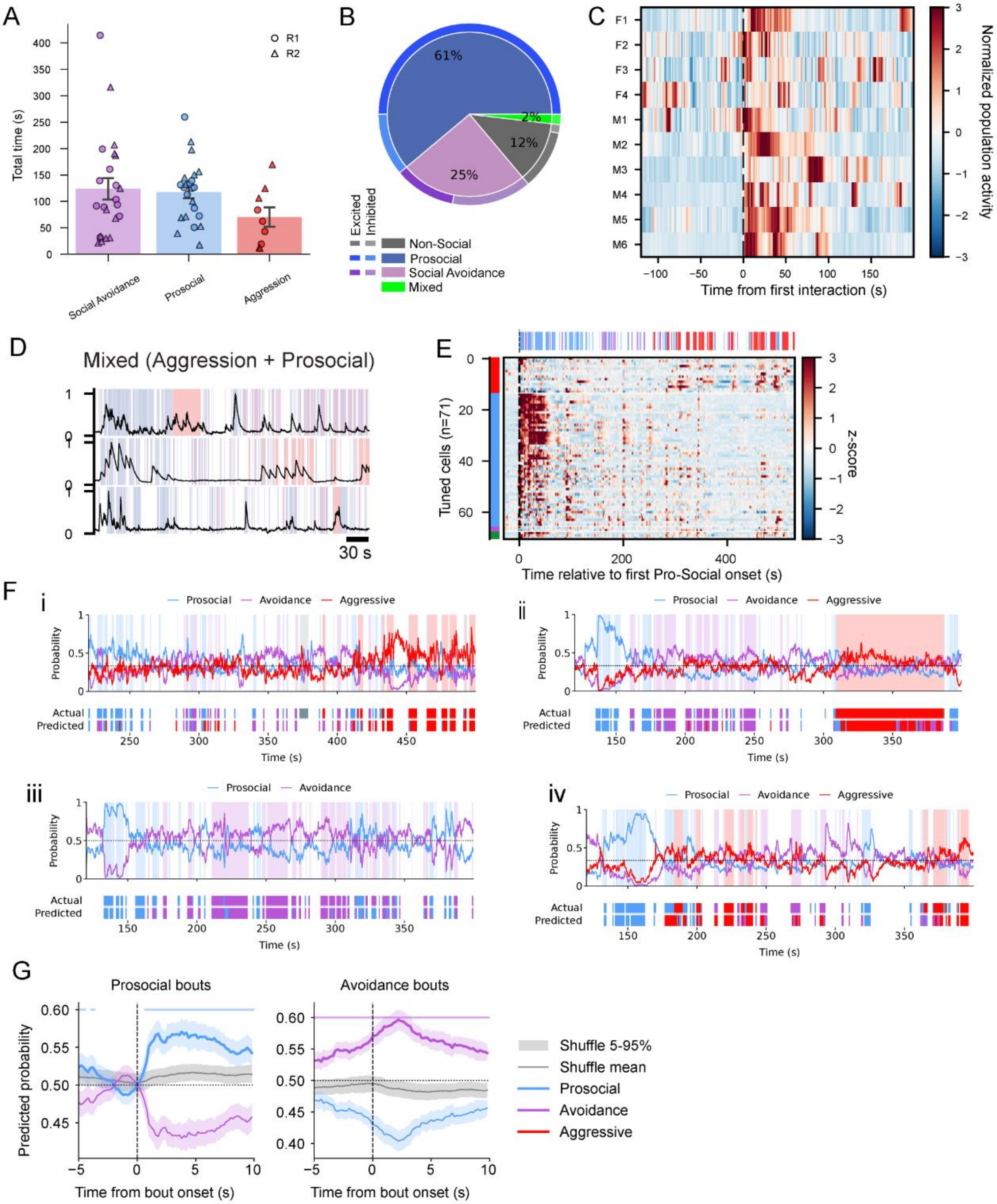

A
Total time (s)
0
50
100
150
200
250
300
350
400
R1
R2
Social Avoidance
Prosocial
Aggression
B
61%
2%
12%
25%
Excited
Inhibited
Non-Social
Prosocial
Social Avoidance
Mixed
C
F1
F2
F3
F4
M1
M2
M3
M4
M5
M6
−100 −50 0 50 100 150
Time from first interaction (s)
3
2
1
0
−1
−2
−3
Normalized population activity
D
Mixed (Aggression + Prosocial)
1
0
1
0
1
0
30 s
E
Tuned cells (n=71)
0
20
40
60
0 200 400
Time relative to first Pro-Social onset (s)
3
2
1
0
−1
−2
−3
z-score
F
i
Prosocial Avoidance Aggressive
Probability
1
0.5
0
Actual
Predicted
250 300 350 400 450
Time (s)
ii
Prosocial Avoidance Aggressive
Probability
1
0.5
0
Actual
Predicted
150 200 250 300 350
Time (s)
iii
Prosocial Avoidance
Probability
1
0.5
0
Actual
Predicted
150 200 250 300 350
Time (s)
iv
Prosocial Avoidance Aggressive
Probability
1
0.5
0
Actual
Predicted
150 200 250 300 350
Time (s)
G
Prosocial bouts
Predicted probability
0.60
0.55
0.50
0.45
−5 0 5 10
Time from bout onset (s)
Avoidance bouts
0.60
0.55
0.50
0.45
0.40
−5 0 5 10
Time from bout onset (s)
Shuffle 5-95%
Shuffle mean
Prosocial
Avoidance
Aggressive

**Figure Supplement 2.** (A) Total time spent performing prosocial, avoidance, and aggressive behavior for each recording trial (R1, before footshock, R2, after footshock). (B) Pie chart depicting the proportion of the cell population tuned to each node of social behavior in trials that did not contain aggression. (C) Heatmap showing scored average population activity across all cells in BNST aligned to first intruder interaction. Each row is a different animal (M=male, F=female) (D) Example cell traces for ‘mixed’ cells tuned to prosocial behavior and aggression. (E) Example heatmap of all tuned cells aligned to first social interaction for one example male mouse. Behavior raster is indicated, aligned to activity, and cells are grouped by the behavior node they are tuned to. (F) Four examples of decoder performance from different animals (female ii-iii and male i, iv). Top row shows behavior ethogram with predicted probability of each node overlaid across time in the session. Bottom row shows actual behavior aligned to predicted behavior from decoder. (G) Bout-aligned average predicted probability for bouts from mice with no aggression, Left: Prosocial, 181 bouts, 9 mice and Right: Avoidance. 229 bouts, 9 mice. Error bars for colored lines indicate SEM. Gray indicates mean and $5^{th}$-$95^{th}$ percentile for shuffled bout-aligned averages. Colored bar above trace indicates time bins where predicted behavior exceeds the $95^{th}$ percentile of the shuffled distribution.

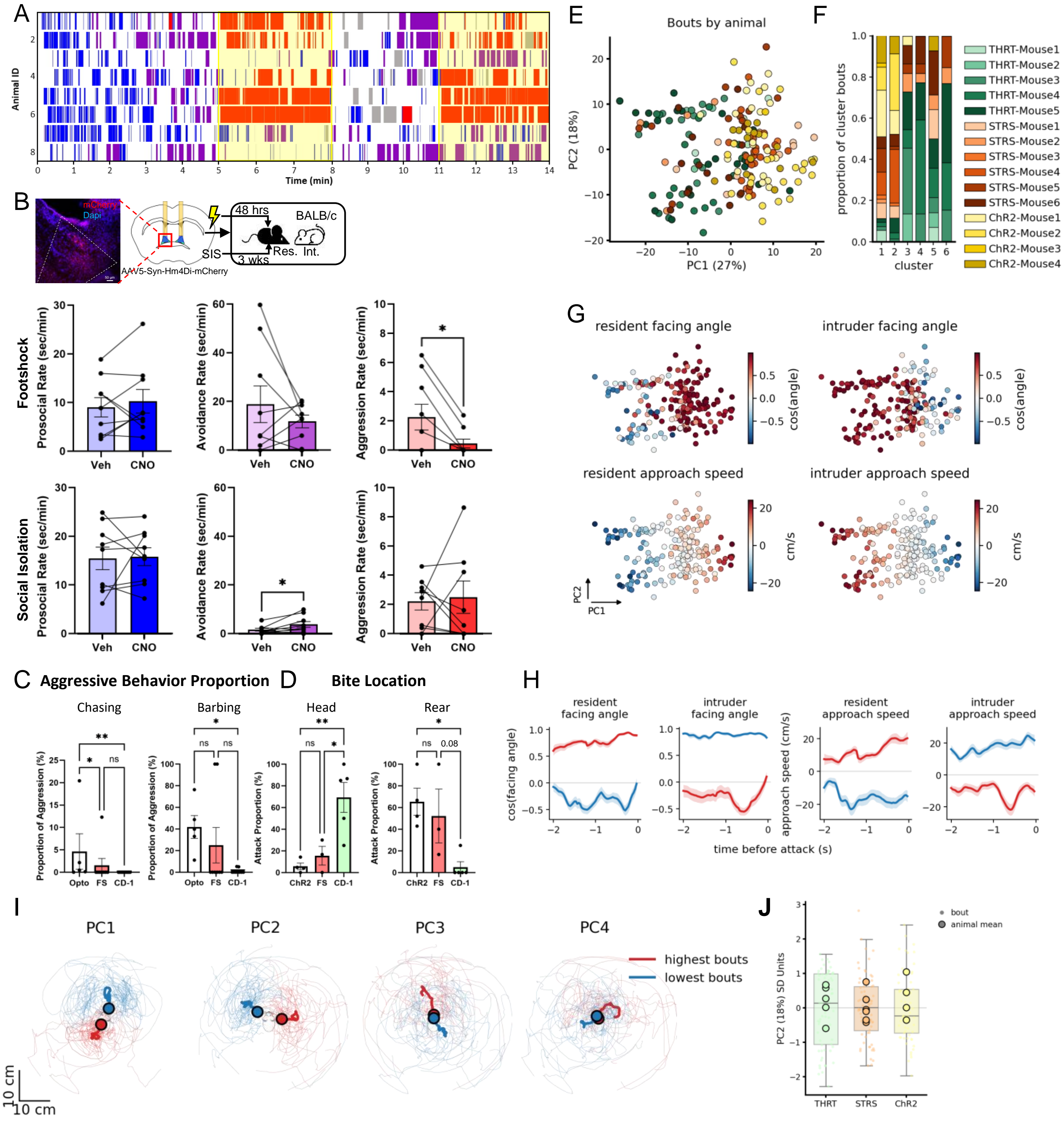

A
Animal ID
2
4
6
8
0 1 2 3 4 5 6 7 8 9 10 11 12 13 14
Time (min)
B
mCherry
Dapi
50 µm
AAV5-Syn-Hm4Di-mCherry
48 hrs
SIS
3 wks
BALB/c
Res. Int.
Footshock
Prosocial Rate (sec/min)
0 10 20 30
Veh CNO
Avoidance Rate (sec/min)
0 20 40 60
Veh CNO
Aggression Rate (sec/min)
0 2 4 6 8 10
*
Veh CNO
Social Isolation
Prosocial Rate (sec/min)
0 10 20 30
Veh CNO
Avoidance Rate (sec/min)
0 20 40 60
*
Veh CNO
Aggression Rate (sec/min)
0 2 4 6 8 10
Veh CNO
C
Aggressive Behavior Proportion
Chasing
Proportion of Aggression (%)
0 5 10 15 20 25
** * ns
Opto FS CD-1
Barbing
Proportion of Aggression (%)
0 20 40 60 80 100
* ns ns
Opto FS CD-1
D
Bite Location
Head
Attack Proportion (%)
0 20 40 60 80 100
** ns *
ChR2 FS CD-1
Rear
Attack Proportion (%)
0 20 40 60 80 100
* ns 0.08
ChR2 FS CD-1
E
Bouts by animal
PC2 (18%)
−20 −10 0 10 20
PC1 (27%)
−20 −10 0 10 20
F
proportion of cluster bouts
0.0 0.2 0.4 0.6 0.8 1.0
1 2 3 4 5 6
cluster
THRT-Mouse1
THRT-Mouse2
THRT-Mouse3
THRT-Mouse4
THRT-Mouse5
STRS-Mouse1
STRS-Mouse2
STRS-Mouse3
STRS-Mouse4
STRS-Mouse5
STRS-Mouse6
ChR2-Mouse1
ChR2-Mouse2
ChR2-Mouse3
ChR2-Mouse4
G
resident facing angle
cos(angle)
0.5 0.0 −0.5
intruder facing angle
cos(angle)
0.5 0.0 −0.5
resident approach speed
cm/s
20 0 −20
intruder approach speed
cm/s
20 0 −20
PC2
PC1
H
resident facing angle
cos(facing angle)
1.0 0.5 0.0 −0.5
−2 −1 0
intruder facing angle
1.0 0.5 0.0 −0.5
−2 −1 0
resident approach speed
approach speed (cm/s)
20 0 −20
−2 −1 0
intruder approach speed
20 0 −20
−2 −1 0
time before attack (s)
I
PC1
PC2
PC3
PC4
highest bouts
lowest bouts
10 cm
10 cm
J
PC2 (18%) SD Units
3 2 1 0 −1 −2
THRT STRS ChR2
bout
animal mean

**Figure Supplement 3.** (A) Chemogenetic inhibition of the dBNST reduces stress-induced aggression (t-test). (B) Behavior raster plots during the resident intruder assay in mice optogenetically stimulated in the dBNST. (C) Optogenetically stimulated mice exhibit a higher proportion of aggressive action as chasing and barbing (Kruskal-Wallis, Dunn’s post hoc test). (D) THRT mice attack the intruder's head at a higher proportion, while ChR2 and STRS mice attack the rear at a higher proportion (One-way ANOVA; Tukey post hoc test). Mean ± SEM. $*p<0.05$, $**p<0.01$. (E) Bouts colored by individual animals in each group in PC space. (F) Cluster occupancy for each animal. (G) Bouts in PC space colored by facing angle (top row) and velocity (bottom row) features of the resident (left) and intruder (right) mouse. (H) Time course of kinematics: approach speed (right), and facing angle (left, cosine = 1 is facing intruder) for the top 15% bouts with highest (red) and lowest (blue) scores on PC1. (I) Approach paths of the bouts at each extreme of PC1–PC4. Average path (thick line) and individual paths (thin lines) of the 15% of bouts (n = 29 of 193) with the highest (red) and lowest (blue) scores on that PC. Dots mark the last frame at attack onset. (J) PC2 scores do not differ across groups (Linear mixed effects model, effect of group $p>0.9$).

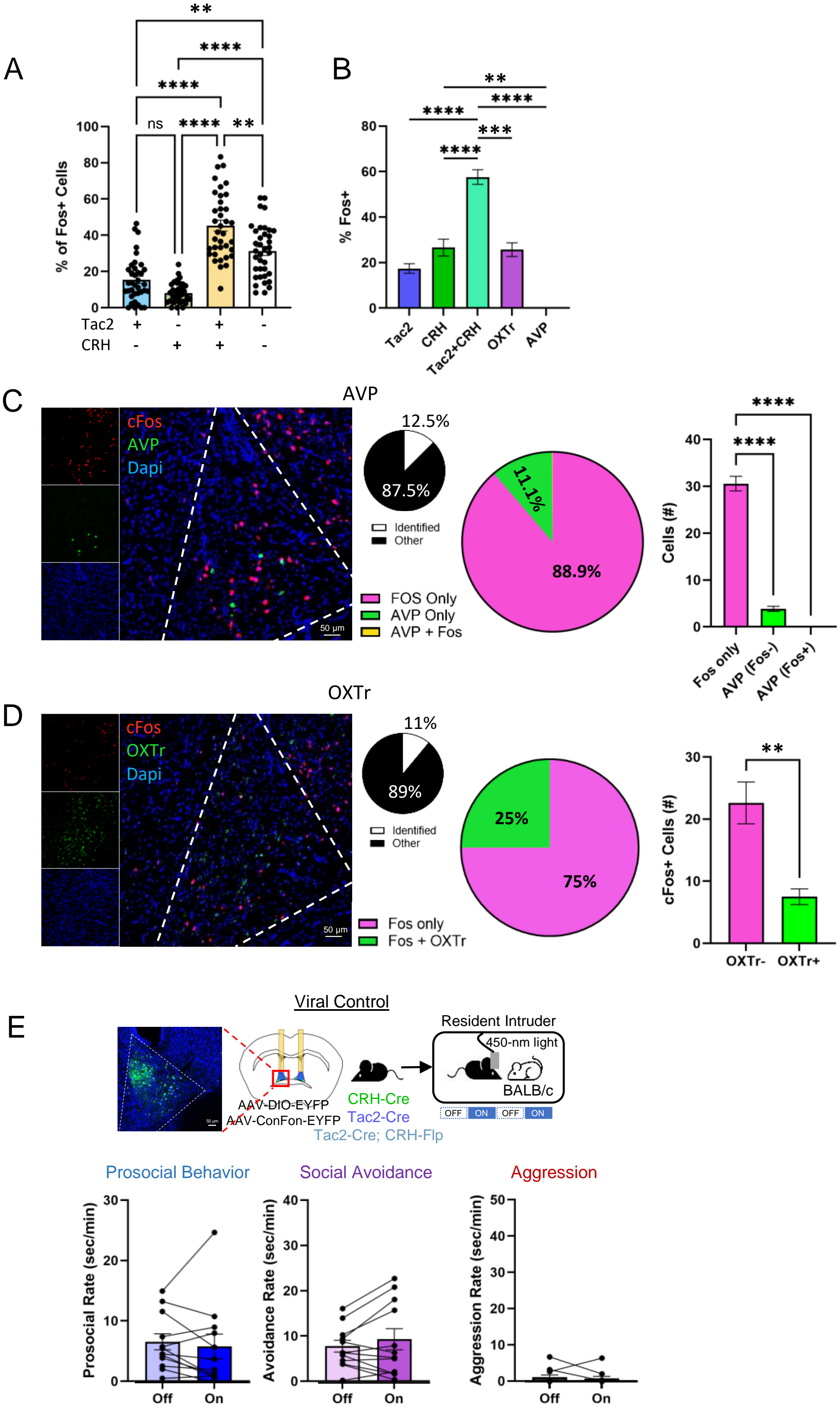

A
% of Fos+ Cells
0 20 40 60 80 100
** 
****
****
ns
****
**
Tac2 + - + -
CRH - + + -
B
% Fos+
0 20 40 60 80
**
****
****
***
****
Tac2
CRH
Tac2+CRH
OXTr
AVP
C
AVP
cFos
AVP
Dapi
50 µm
12.5%
87.5%
Identified
Other
11.1%
88.9%
FOS Only
AVP Only
AVP + Fos
Cells (#)
0 10 20 30 40
****
****
Fos only
AVP (Fos-)
AVP (Fos+)
D
OXTr
cFos
OXTr
Dapi
50 µm
11%
89%
Identified
Other
25%
75%
Fos only
Fos + OXTr
cFos+ Cells (#)
0 10 20 30
**
OXTr-
OXTr+
E
Viral Control
50 µm
AAV-DIO-EYFP
AAV-ConFon-EYFP
CRH-Cre
Tac2-Cre
Tac2-Cre; CRH-Flp
Resident Intruder
450-nm light
BALB/c
OFF ON OFF ON
Prosocial Behavior
Prosocial Rate (sec/min)
0 10 20 30
Off On
Social Avoidance
Avoidance Rate (sec/min)
0 10 20 30 40
Off On
Aggression
Aggression Rate (sec/min)
0 10 20 30 40 50
Off On

**Figure Supplement 4.** (A) CRH and Tac2 co-expressing cells represent a higher proportion of cFos+ cells (Nested one-way ANOVA, Tukey post hoc test). (B) CRH and Tac2 co-expressing cells express cFos at a higher percentage than other peptide-defined populations (Nested one-way ANOVA, Tukey post hoc test). (C) AVP-expressing neurons do not exhibit cFos co-expression following social interaction. (D) OXTR-expressing neurons exhibit modest cFos co-expression following social interaction. (E) There are no effects of light stimulation in viral control mice (paired t-test). Mean ± SEM. *$p<0.05$, **$p<0.01$, ***$p<0.001$., ****$p<0.0001$.

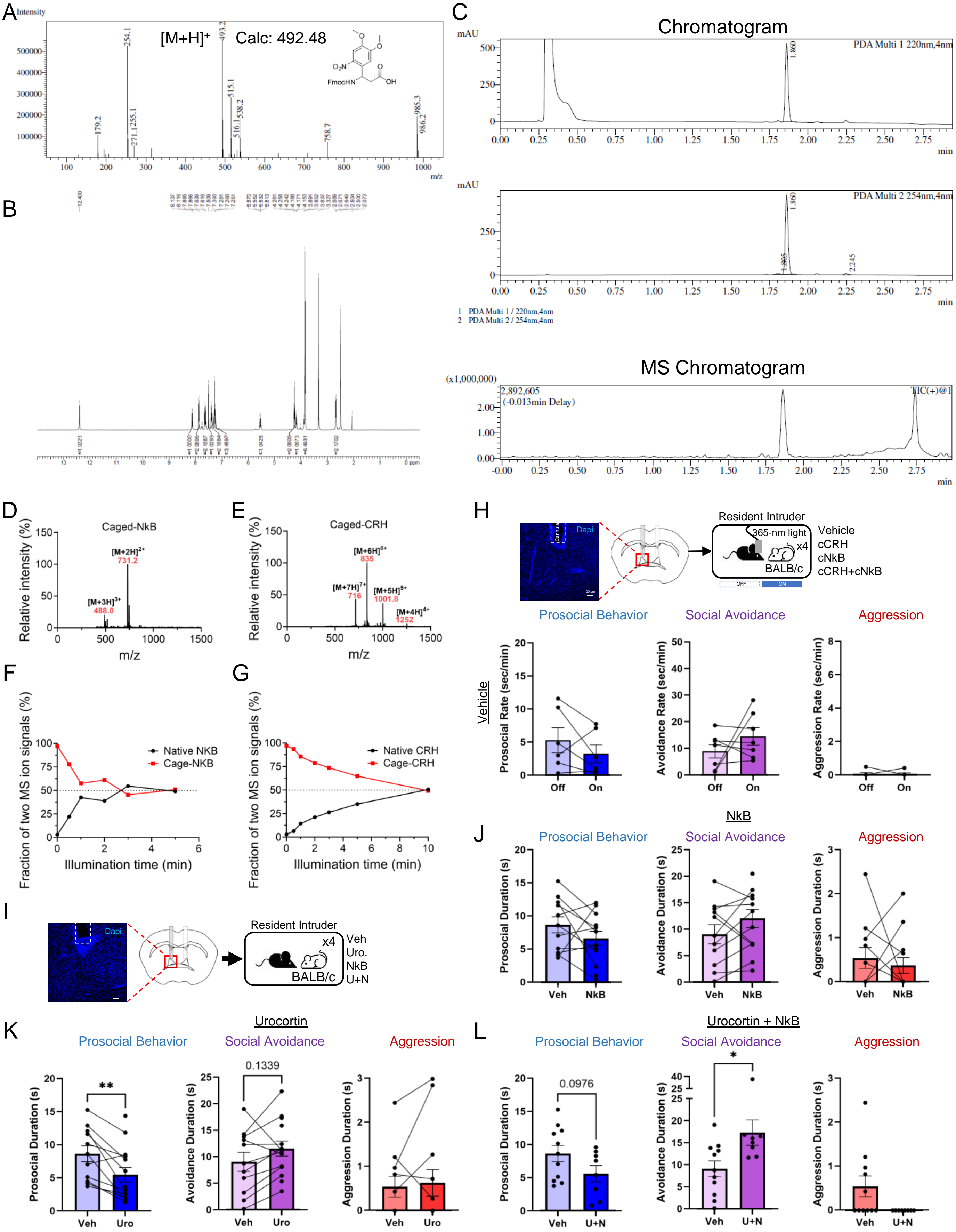

A
Intensity
500000 400000 300000 200000 100000
179.2
254.1
255.1
271.1
493.2
515.1
516.1
538.2
758.7
985.3
986.2
$[M+H]^+$ Calc: 492.48
$O_2N$
O
O
O
OH
FmocHN
100 200 300 400 500 600 700 800 900 1000
m/z
B
12.400
8.137 8.116 7.885 7.866 7.639 7.616 7.509 7.393 7.281 7.268 7.251
5.570 5.552 5.532 5.513
4.261 4.258 4.242 4.188 4.171 4.153 3.891 3.852 3.837 3.327
2.689 2.671 2.649 2.504 2.500 2.073
1.0321
1.0000 2.0895 2.1687 1.0293 2.1684 3.4897
1.0425
2.0605 1.0673 6.4931
2.1702
13 12 11 10 9 8 7 6 5 4 3 2 1 0 ppm
C
Chromatogram
mAU
PDA Multi 1 220nm,4nm
500 250 0
1.860
0.00 0.25 0.50 0.75 1.00 1.25 1.50 1.75 2.00 2.25 2.50 2.75
min
mAU
PDA Multi 2 254nm,4nm
250 0
1.805
1.860
2.245
0.00 0.25 0.50 0.75 1.00 1.25 1.50 1.75 2.00 2.25 2.50 2.75
min
1 PDA Multi 1 / 220nm,4nm
2 PDA Multi 2 / 254nm,4nm
MS Chromatogram
(x1,000,000)
2,892,605
(-0.013min Delay)
TIC(+)@1
2.00 1.00 0.00
-0.00 0.25 0.50 0.75 1.00 1.25 1.50 1.75 2.00 2.25 2.50 2.75
min
D
Caged-NkB
Relative intensity (%)
150 100 50 0
$[M+2H]^{2+}$
731.2
$[M+3H]^{3+}$
488.0
0 500 1000 1500
m/z
E
Caged-CRH
Relative intensity (%)
150 100 50 0
$[M+6H]^{6+}$
835
$[M+7H]^{7+}$
716
$[M+5H]^{5+}$
1001.8
$[M+4H]^{4+}$
1252
0 500 1000 1500
m/z
F
Fraction of two MS ion signals (%)
100 75 50 25 0
Native NKB
Cage-NKB
0 2 4 6
Illumination time (min)
G
Fraction of two MS ion signals (%)
100 75 50 25 0
Native CRH
Cage-CRH
0 2 4 6 8 10
Illumination time (min)
H
Cannula
Dapi
50 µm
Resident Intruder
365-nm light
x4
BALB/c
OFF
ON
Vehicle
cCRH
cNkB
cCRH+cNkB
Vehicle
Prosocial Behavior
Prosocial Rate (sec/min)
20 15 10 5 0
Off On
Social Avoidance
Avoidance Rate (sec/min)
50 40 30 20 10 0
Off On
Aggression
Aggression Rate (sec/min)
8 6 4 2 0
Off On
I
Dapi
Resident Intruder
x4
BALB/c
Veh
Uro.
NkB
U+N
J
NkB
Prosocial Behavior
Prosocial Duration (s)
20 15 10 5 0
Veh NkB
Social Avoidance
Avoidance Duration (s)
25 20 15 10 5 0
Veh NkB
Aggression
Aggression Duration (s)
3 2 1 0
Veh NkB
K
Urocortin
Prosocial Behavior
Prosocial Duration (s)
20 15 10 5 0
**
Veh Uro
Social Avoidance
Avoidance Duration (s)
25 20 15 10 5 0
0.1339
Veh Uro
Aggression
Aggression Duration (s)
3 2 1 0
Veh Uro
L
Urocortin + NkB
Prosocial Behavior
Prosocial Duration (s)
20 15 10 5 0
0.0976
Veh U+N
Social Avoidance
Avoidance Duration (s)
40 25 25 20 15 10 5 0
*
Veh U+N
Aggression
Aggression Duration (s)
3 2 1 0
Veh U+N

**Figure Supplement 5.** (A) MS spectrum (insert) the chemical structure of Fmoc-photolabile group; (B) 1H NMR spectrum; (C) LC-MS chromatogram. Mass spectrum of (D) caged-NKB and (E) caged-CRH. (F) Summary of cage-NkB (10 µM) dissolved in 1% DMSO-PBS after being illuminated with 365 nm, 3 mW light for the indicated time periods, as measured by LCMS. (G) Summary of cage-CRH (10 µM) dissolved in 1% DMSO-PBS after being illuminated with 365 nm, 3 mW light for the indicated time periods, as measured by LCMS. (H) Vehicle condition for uncaging experiment. Light stimulation has no behavioral effect in vehicle control (paired t-test). (I) Schematic of experimental design for Nk3r and CRHR agonist infusion experiment. (J) Infusion of NkB has no effect on behavior, compared to vehicle control (paired t-tests). (K) Infusion of Urocortin decreases prosocial behavior, compared to vehicle control (paired t-tests). (L) Infusion of Urocortin and NkB increases social avoidance, compared to vehicle control (unpaired t-tests). Mean ± SEM. *$p<0.05$, **$p<0.01$.
